# Spatially organized striatal dopamine distinguishes self-generated from external errors

**DOI:** 10.64898/2026.12.13.773658

**Authors:** Yirat Henshke, Amit Shustak, Eran Lottem, Mati Joshua

## Abstract

Reward prediction errors (RPEs) associated with midbrain dopamine provide a mechanism for evaluating unexpected events. But what happens when an agent’s own behavior causes an expected outcome to go awry? Does dopamine monitor these failures, and are failures coded in the same way as RPEs? We measured striatal caudate dopamine using a genetically encoded sensor in two monkeys performing eye-movement tasks. Errors were generated either by the stochastic structure of the task itself, or by failures in the monkeys’ own behavior. The dopamine recordings revealed a shared anterior-posterior organization of responses to failures and probabilistic reward omissions, with canonical decreases anteriorly and atypical increases posteriorly. Failure-related increases were far larger than expected from coding of reward omission. These results show that dopamine responses distinguish failures from errors arising from unexpected events in the external world, suggesting that dopamine contributes to the neural basis of error agency.

## Introduction

Adaptive behavior depends on learning from errors. These errors can arise from stochastic events or changes in the external world, leading to unexpected outcomes^1^. They can also arise from one’s own behavior, such as impulsive actions or wrong choices that fail to achieve the intended goal despite a predictable environment^2,3^. We refer to errors that originate from one’s own behavior as *self-generated errors*, regardless of their outcome, and to those that result in loss of the reward as *failures*. Reward prediction errors (RPEs), defined as the difference between expected and actual rewards, provide a well-established framework for understanding errors arising from unexpected outcomes^4–6^. RPEs have been studied primarily under externally imposed uncertainty, such as probabilistic rewards^7–10^ or changing action–outcome contingencies^11,12^, whereas failures have received much less attention, leaving the role of RPEs in failures unknown. Because failures arise from one’s own actions, their consequences can be predicted before execution, and standard reinforcement learning models posit little or no RPE^1^. Yet the ability to recognize one’s own actions as the source of an error is fundamental to adaptive behavior^13^. Thus, whether RPE mechanisms are engaged during failures, and how the brain differentiates between error types, remain unclear^14^.

Dopamine activity has been closely linked to RPEs^4–6,15–17^, making it a natural system for investigating whether errors arising from different sources are represented by a common neural mechanism. One possibility is that dopamine does not code failures, either because their consequences are fully expected and therefore generate no RPE, or because dopamine signaling is restricted to errors arising from external events. A second possibility is that dopamine codes failures as unexpected events, with responses comparable to RPEs for external errors. A third possibility is that dopamine codes failures through signals distinct from RPEs, indicating that dopamine incorporates information about the source of an error beyond the reward outcome alone.

To test these possibilities, we used a genetically encoded dopamine sensor^18,19^ with fiber photometry to record caudate dopamine signals in monkeys performing eye-movement tasks with systematically varied reward magnitude and probability. When the monkeys followed the task rules, dopamine tracked the RPEs arising from unexpected external outcomes. We found a previously unknown anterior-to-posterior gradient in the sign of caudate dopamine responses to reward omission that shifted from the canonical decreases predicted by RPEs to atypical increases in dopamine levels. Responses to impulsive failures followed the same organization with decreases comparable in size to the RPEs for external errors, whereas the increases were far larger than RPE coding would predict. Responses to other self-generated errors, choice errors and fortuitous successes, further supported this topographical organization. Together, these findings reveal a topographic division of caudate dopamine signaling, in which canonical RPEs and self-generated error signals map onto distinct anterior–posterior territories, allowing self-generated errors to be signaled separately from their reward feedback.

## Results

### Measuring dopamine signals in the monkey caudate

To measure dopamine, we expressed the genetically encoded dopamine sensor GRAB-DA2m^18^ in the caudate nucleus of two monkeys and measured fluorescence using fiber photometry (Figure 1A). The recordings yielded clear, trial-to-trial reproducible signals at sub-second temporal resolution (Figures 1B and 1C) that differed markedly from the isosbestic control signal (Figure S1), demonstrating that the fiber photometry reliably measured dopamine levels during behavior. We recorded from 47 sites distributed across the right caudate nucleus of two monkeys (25 in Monkey I and 22 in Monkey L).

**Figure 1.**
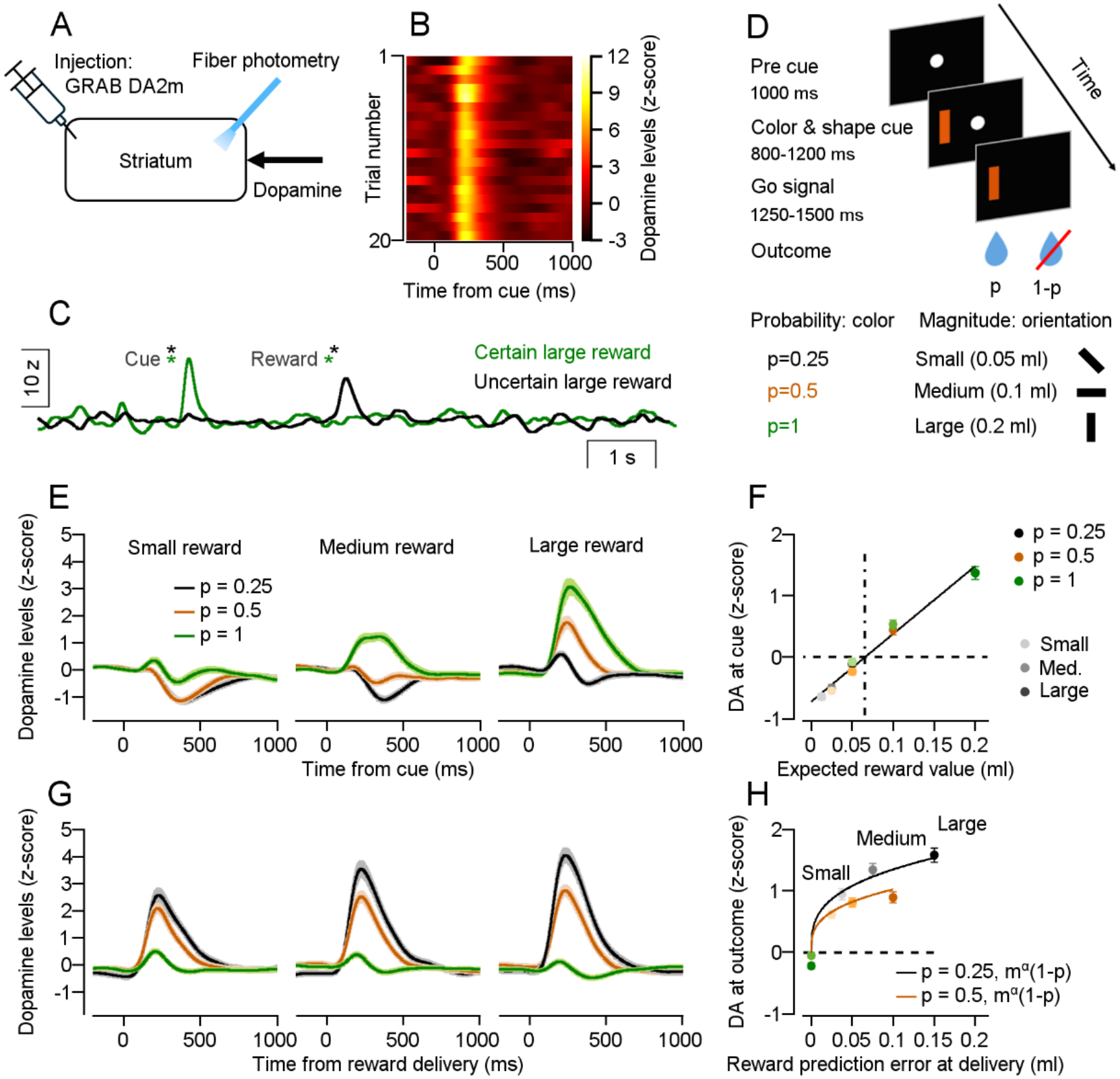
Properties of reward prediction error coding by caudate dopamine. **A.** Schematic of GRAB DA2m injection into the caudate and fiber photometry recording of dopamine-dependent fluorescence. **B.** Cue aligned dopamine signals from all P = 1 large reward trials in one example site. Each row represents one trial, and color indicates the z-scored dopamine signal. **C.** Dopamine signals from two individual trials in the same site: a certain (p=1) large reward trial (green) and an uncertain (p=0.25) large reward trial (black). Asterisks mark cue onset and reward delivery. **D.** Schematic of the saccade task. The white dot indicates the fixation spot, and the orange bar represents the peripheral cue signaling reward size and probability. Upon disappearance of the fixation spot, the cue becomes the saccade target. Drops of water represent the reward outcome. The cue–reward association is illustrated for monkey L and reversed for monkey I; actual colors differed. **E, G.** Cue and outcome aligned dopamine signals averaged across sites (N = 47) for each combination of reward probability and magnitude, averaged across cue directions (left/right). Colors indicate reward probability, and panels indicate reward magnitude. **F, H.** The dopamine response as a function of expected value in the cue **(F**) and RPE at reward delivery (**H**); each circle represents one reward condition. Colors indicate reward probability and a light-to-dark gradient indicates reward magnitude. Responses were averaged from 100 to 750 ms after cue onset and outcome. In **H,** solid lines indicate the sublinear fit. In all panels shading or error bars represent SEM across recording sites.

### Eye movement task manipulating reward magnitude and probability

To test how dopamine coded the RPE across different reward dimensions, we manipulated reward probability and magnitude in a saccade task (Figure 1D). Each trial began with the fixation of a central target. A peripheral bar then appeared to the left or right of the fixation. The color and orientation of the bar specified one of three reward probabilities (0.25, 0.5, or 1) and one of three reward magnitudes (0.05, 0.1, or 0.2 ml; termed small, medium, and large), thereby serving as a cue for the upcoming reward value. We reversed the mapping of the visual features and reward variables between monkeys to control for biases related to color and orientation. After a variable delay, the central fixation target disappeared, instructing the monkeys to make a saccade to the peripheral cue. Successful completion resulted in delivery or omission of the indicated reward according to the assigned probability. This task design allowed us to systematically manipulate reward predictions to examine (1) how probability and magnitude are combined in dopamine coding, (2) the distribution of dopamine signals across the caudate, and (3) dopamine responses to self-generated errors.

### Integration of reward probability and magnitude in RPE coding

To test how reward magnitude and probability were integrated into RPE coding^20^, we first averaged the dopamine signals across all recording sites (Figure 1E and 1G). As expected from RPE coding, the dopamine responses increased with both reward probability and magnitude when the value was revealed at cue onset (Figure 1E). Within each reward magnitude, responses were larger for higher probabilities, and within each probability, responses were larger for larger rewards.

To test whether dopamine integrated reward probability and magnitude according to the canonical RPE model, we calculated the expected value (EV) as magnitude × probability (*M* × *P*). Since the cues were uniformly weighted and randomly interleaved, the cue-evoked RPE was predicted to scale with EV, (RPE ∝ EV) and cross zero at the mean 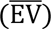^1^. We therefore plotted the average cue response for each condition against *EV* (Figure 1F).

The responses were consistent with predictions of RPE coding based on EV. The cue responses across conditions were highly correlated with EV (Pearson’s r = 0.989, p =4.51 × 10^−7^). In addition, cues with the same EV evoked similar dopamine responses despite differing in reward probability and magnitude (shown in Figure 1F as points with the same EV but different colors). We later compared these objective EVs with subjective measures of value. Further, cues associated with lower EV evoked decreases in dopamine, whereas cues associated with higher EV evoked positive transients (Figure 1E and 1F). Quantification indicated that the dopamine responses changed sign near 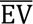 (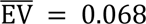 versus 0.066 ml, intercept with horizontal axis of the linear fit in Figure 1F). This sign reversal was precisely predicted by an RPE computation in which dopamine reflected the difference between the value signaled by the cue and the expected value just before cue onset rather than the cue value itself.

At reward delivery, dopamine modulation revealed systematic deviations from canonical RPE coding in the joint contributions of reward magnitude and probability. When magnitude and probability were considered separately, the dopamine responses qualitatively followed RPE predictions (Figure 1G): for a given magnitude, responses were larger when rewards were less probable, and when reward delivery was certain (P=1), the responses were nearly absent across magnitudes, as expected by RPE coding, but not by value coding. However, the effect of reward magnitude was modest, with larger rewards only producing slightly larger responses under uncertainty (e.g., compare the orange traces across conditions in Figure 1G).

To quantify this relationship, we calculated RPE as the difference between the delivered reward value and the expected value immediately before outcome delivery (*M* −*M* × *P*). Plotting dopamine responses against these RPE values revealed a sublinear increase with RPE (Figure 1H) that deviated from the linear RPE-dopamine relationship predicted by canonical RPE coding. The RPE-dopamine relationships for different reward probabilities did not collapse onto a single sublinear function, but instead showed distinct, non-overlapping relationships across magnitudes for each probability. This pattern cannot be explained by a simple monotonic compression of the RPE signal arising either from neural mechanisms or measurement limitations such as a neural ceiling effect or restricted sensor dynamic range. We therefore modeled dopamine responses as proportional to the RPE computed using a nonlinear reward magnitude term^6,21^ 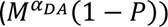, where α quantifies the degree of nonlinearity in reward magnitude. This model provided an excellent fit to the outcome responses (Figure 1H; R² = 0.973), with α = 0.32 indicating strongly sublinear scaling of reward magnitude. This sublinearity contrasted with the nearly linear scaling of the cue-onset responses (linear fit shown in Figure 1F; best-fitting α = 0.86 for the cue responses). Thus, the dopamine responses at reward delivery combined a sublinearly scaled reward magnitude with reward probability.

### Reward omission reveals an anterior–posterior organization of caudate dopamine signals

We next examined dopamine responses to reward omission. In accordance with negative RPE coding, previous studies have reported decreases in population dopamine activity following reward omission^5,7,19^. However, the spatial sampling of dopamine signals across the caudate revealed systematic deviations from this population view. Although many sites displayed the canonical dopamine decrease after reward omission, a distinct subset showed the opposite response, with dopamine increases. This heterogeneity is evident in the site-by-site analysis in Figure 2A, where many sites show a clear post-omission decrease (blue band), whereas others exhibit dopamine increases (red band).

**Figure 2.**
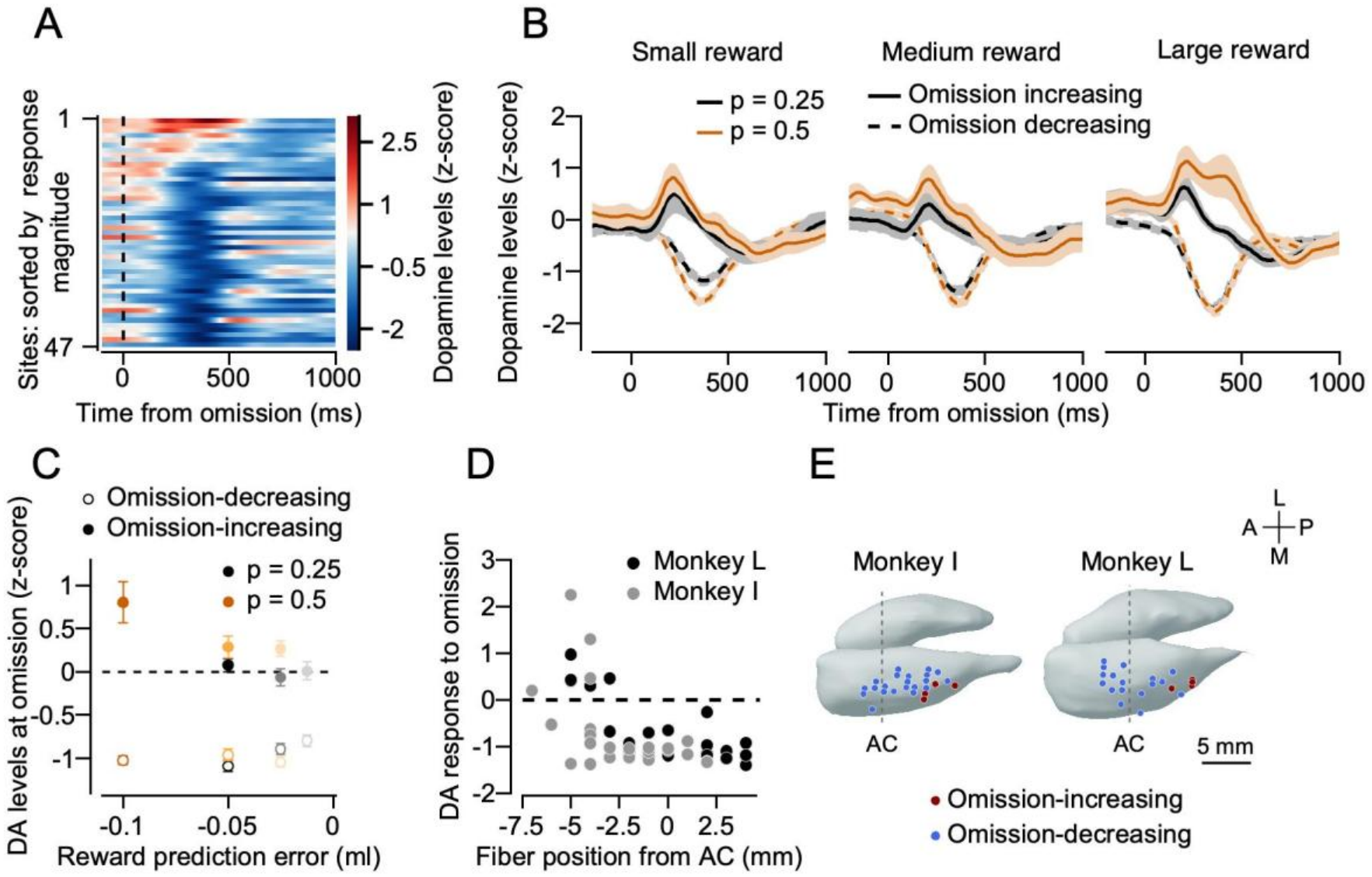
Anatomical organization of reward omission responses along the caudate. **A.** Dopamine signals aligned to reward omission in the p = 0.5, large-reward condition. Each row represents one recording site. Recording sites are ordered by omission response magnitude, averaged over 100–500 ms following omission. **B.** Omission-aligned dopamine signals in omission-increasing and omission-decreasing sites (N = 8 and 39). Solid and dashed lines indicate increasing and decreasing omission sites. Colors indicate reward probability, and panels are separated by reward magnitude. **C.** Relationship between omission response and reward prediction error. Each circle represents one reward condition. Open and filled circles indicate decreasing and increasing omission sites. Colors indicate reward probability and a light-to-dark gradient indicates reward magnitude. Shading or error bars represent SEM across recording sites. **D.** Relationship between the omission response and recording position along the caudate anterior–posterior axis, defined by the anterior commissure–posterior commissure (AC–PC) axis. Responses were averaged over 100–500 ms after reward omission. Each circle represents one recording site, and colors indicate monkeys. **E.** Anatomical reconstruction of the fiber photometry recording sites in the caudate of both monkeys. Each dot indicates one recording site, colored by its response to reward omission (red, omission-increasing; blue, omission-decreasing). Dashed lines mark the plane of the anterior commissure (AC). Scale bar, 5 mm.

We next examined how omission signals varied across reward conditions. We found that decreasing and increasing responses persisted across reward magnitudes and probabilities, with the increases appearing slightly earlier than the decreases and both showing modest parametric modulation within each group (Figure 2B). To quantify these early increase responses during omission, we averaged dopamine in a 100-500 ms window after omission. Dopamine in the omission-increasing sites significantly correlated with RPE (−*M* × *P*) (Figure 2C, slope = −8.82 z-score/ml, Pearson’s r = −0.882, p = 0.020). Consistent with studies of dopamine neural activity^4,22,23^, RPE coding by the omission-decreasing sites was weak (Figure 2B and 2C), and average dopamine levels did not significantly correlate with RPE (slope = 1.85 z-score/ml, Pearson’s r = 0.538, p =0.271). Direct comparison between the two groups indicated stronger modulation with RPE for increasing sites (p=0.017, Mann–Whitney test on the absolute RPE slopes for each recording site).

We next investigated whether this diversity in omission responses reflected an underlying anatomical organization. The sign of the omission responses was related to anterior-posterior position along the caudate (Figure 2D and 2E; <u>interactive visualization</u>). Omission-increasing responses were observed at posterior sites (8/28 posterior sites versus 0/19 sites at or anterior to the anterior commissure (AC) plane; P = 0.0146, Fisher’s exact test). This identified a previously unrecognized anatomical organization of dopamine omission responses within the caudate.

To test how omission-increasing and decreasing sites coded RPE during the cue and reward delivery epochs, we calculated the average responses for each subgroup (Figure S2) and quantified their relationship with RPE (Figure S3). As observed in the full population, both subgroups showed a positive linear relationship with RPE during the cue period (Figure S3A and S3B), indicating that omission-increasing sites did not consistently reflect an inverse relationship with RPE^24^. During reward delivery, both groups showed sublinear weighting of reward magnitude (Figure S3C and S3D). This sublinearity was more pronounced for the omission-increasing sites (*α_DA_* = 0.16 versus 0.34). The overall responses during reward delivery were weaker in the posterior sites. We quantified this weaker modulation during reward delivery by calculating the ratio of reward-to-cue responses (Figure S4A). Omission responses were negatively correlated with this ratio, such that the sites with larger positive omission responses tended to have smaller reward-to-cue response ratios (Figure S4B). This analysis also revealed a second anatomical gradient: the reward-to-cue response ratio tended to be larger at more anterior recording sites (Figure S4C).

Taken together, these findings reveal previously unknown diversity and anatomical gradients in dopamine responses. We used this next as a reference, to examine how dopamine encodes errors arising from the monkeys’ own behavior.

### Impulsive failures evoke dopamine responses

Impulsive behavior was the first scenario we examined in which the trial outcome depended on the monkeys’ own actions. The monkeys occasionally broke fixation impulsively between cue onset and the go signal, causing the task to abort the trial and repeat the same condition after a delay (1.5s). Overall, the probability of these impulsive failures increased with increasing expected value: higher-value trials produced more premature failures (Figure 3A; see Figure S5A and S5B for each monkey). This pattern is a hallmark of self-defeating impulsivity^3^ and is the opposite of the pattern expected from a motivational enhancement of inhibitory control^25^. Failure hazard indicated that the rate of failure was the highest shortly after cue presentation and increased again as the go signal approached (Figure 3B).

**Figure 3.**
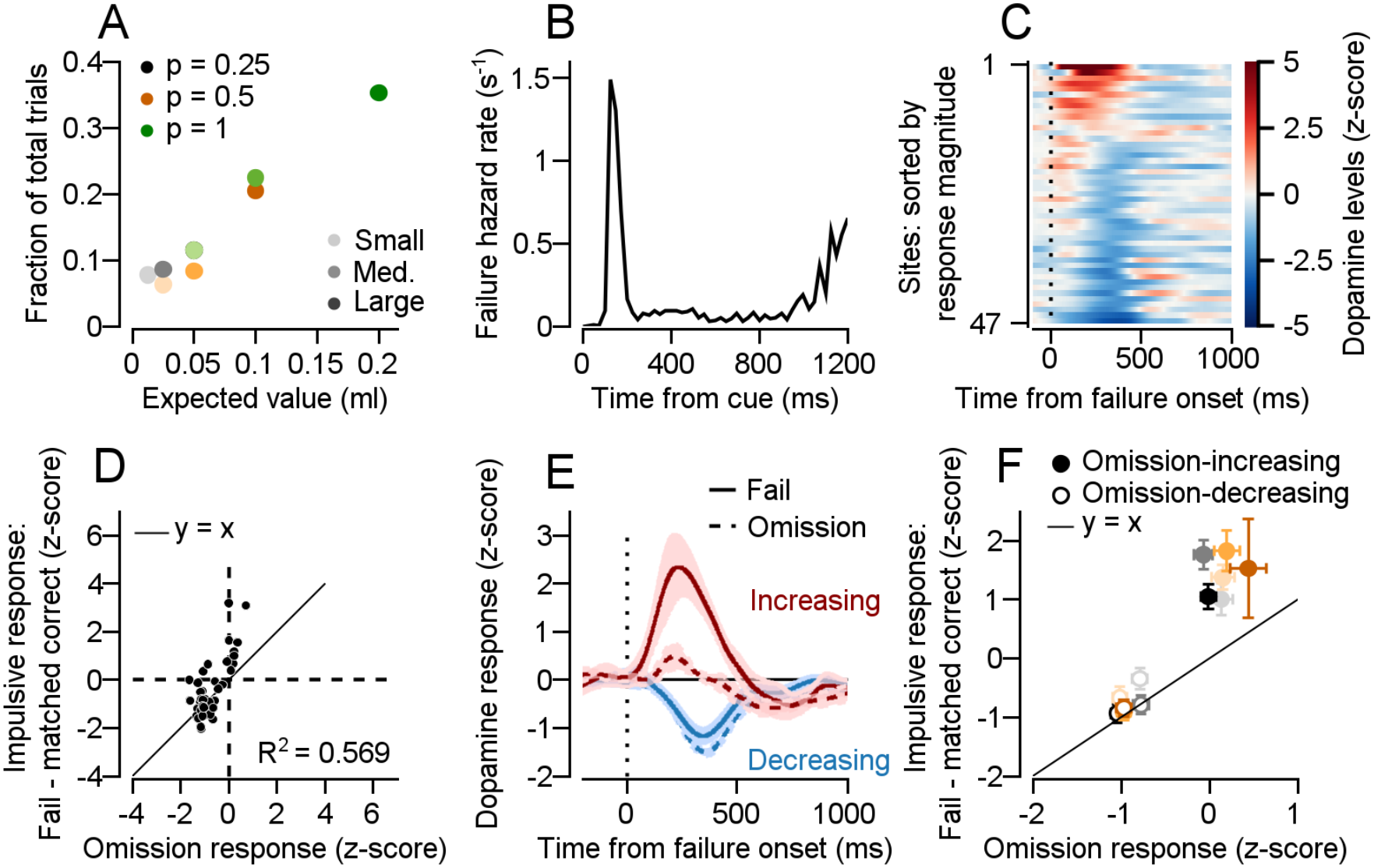
Dopamine responses to impulsive failures. **A.** Fraction of trials failed at the cue epoch as a function of expected value. Colors indicate reward probability and a light-to-dark gradient indicates reward magnitude. **B.** Hazard rate of failures during the cue epoch combined for all task conditions. **C.** Dopamine signals aligned to failure onset. Each row represents the average of all failures in a single recording site. Recording sites are sorted by failure response magnitude (100–500 ms after failure onset). **D**. Comparison of response to failure and omission. Each circle represents one site, plotting the average response across all failures minus matched-correct (vertical), against the average response across omission conditions (horizontal), (100–500 ms after failure and omission onset). **E.** Temporal comparison of failure and omission responses. Sites were classified using split-half classification into omission-increasing (red, N = 7) and omission-decreasing (blue, N = 39) groups. Solid traces show failure minus matched correct responses and dashed traces show omission responses matched to the corresponding failure condition. **F.** Comparison of failure response and omission responses across matched reward conditions using the same split-half classification. Filled and open circles indicate omission-increasing and omission-decreasing sites; line indicates y = x. Colors indicate reward probability and a light-to-dark gradient indicates reward magnitude. In all panels error bars or shading represent SEM across recording sites.

Failures evoked rapid dopamine responses whose polarity varied across sites (Figure 3C). To quantify the failure responses, we calculated the difference between failed trials and condition-matched correct trials, with both aligned to the time of failure onset (see Figure S5C and S5D for average responses before this correction).

### Similarities and differences in the coding of omission and impulsive failures

Next, we tested whether dopamine responses to failures and omissions shared a common organization. A site-by-site comparison of the average failure and omission responses revealed a positive correlation (Figure 3D, Pearson’s r = 0.75, p = 9.3 × 10^−10^). Most recording sites fell in the first and third quadrants, indicating that dopamine responses to failures and reward omissions were largely matched in sign across sites. Thus, errors arising from task stochasticity and failures engaged dopamine signals with a shared response polarity.

If failure responses reflect RPE coding, we would expect them to be similar or weaker than omission responses. Reduction in RPE magnitude can arise from temporal discounting, or because the monkeys may have predicted these failures. By contrast, larger responses during failures would indicate additional mechanisms beyond RPE coding. We therefore quantitatively compared the omission and failure responses. To test these responses unbiasedly, we classified sites according to their omission responses using a split-half procedure (see Methods) and also excluded failures in the P = 1 conditions, which did not include omissions. The average temporal profiles revealed that omission-increasing sites showed a larger response to failures than to omissions, whereas the two responses closely overlapped in omission-decreasing sites (Figure 3E). Quantification confirmed this: failure responses were significantly larger than omission responses in omission-increasing sites (P = 0.0156; Wilcoxon signed-rank test, 100–500 ms after the event), but not in omission-decreasing sites (P = 0.127). Thus, omission-increasing, but not omission-decreasing sites coded failures beyond their RPE-related omission responses. When examining responses across reward conditions, omission-increasing sites consistently showed enhanced failure responses relative to omission responses across all reward conditions (Figure 3F, filled dots), whereas failure and omission responses in omission-decreasing sites remained similar across conditions (Figure 3F, open dots).

Finally, the timing of dopamine responses during failures constrains their possible causal relationship to impulsivity: responses emerging after the impulsive action would indicate a feedback signal, whereas responses preceding the action would be consistent with a causal role. The average temporal profile revealed modulation after but not before failure (Figure 3E, solid traces). Dopamine activity in the 500 ms preceding failure overlapped with that of condition-matched correct trials in both groups (omission-increasing sites: P = 0.461; omission-decreasing sites: P = 0.994, Wilcoxon signed-rank tests, including all failure conditions), indicating no detectable pre-failure modulation.

### Fortuitous successes evoked diverse site-specific dopamine responses

Impulsive failures are cases in which a self-generated error prevents an expected reward. This raises the question of whether and how dopamine codes the opposite regime of self-generated errors, in which behavior results in a surprising success. Saccades initiated after the go signal but too close to have been a response to it provided a complementary scenario.

The latency of visually driven saccades is longer than 100 ms^26,27^. However, in 3.95% of the trials, saccades were initiated less than 100 ms after the go signal (Figure 4A). These saccades were directed toward the target and were considered correct responses. They were similar to the late impulsive saccades in that neither was triggered by the go signal and both increased with EV (Pearson’s r = 0.894, p = 0.0012), but they differed in their outcome. We therefore defined these trials in which the saccade occurred less than 100 ms after the go signal as *lucky trials*.

**Figure 4.**
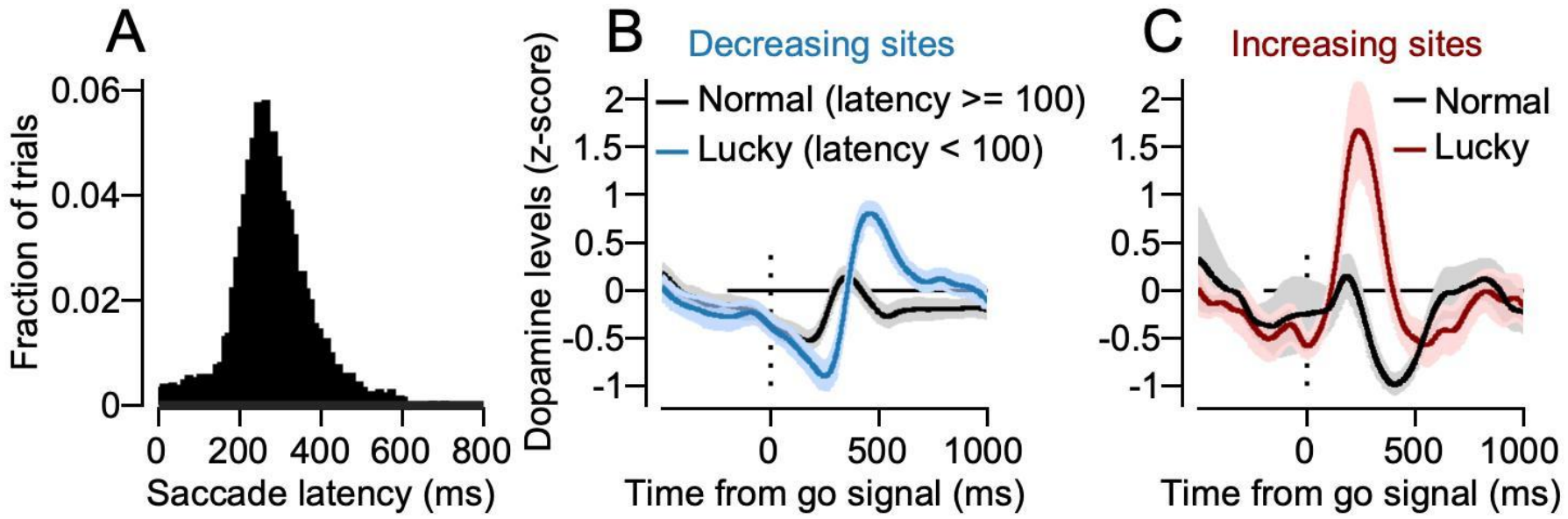
Dopamine responses to fortuitous successes. **A.** Distribution of saccade latencies. Lucky trials were defined as trials with saccade latencies below 100 ms. **B, C.** Go aligned dopamine signals on trials with short latency (lucky) and matched trials with longer latency, shown separately for failure-decreasing (B, N = 36) and failure-increasing (C, N = 9) recording sites. Each lucky trial (N = 182) was matched to the mean of the normal trials from the same recording site, reward condition and cue-to-go interval. Lucky trials are shown in blue for failure-decreasing sites (B) and red for failure-increasing sites (C); matched normal trials are shown in black. Traces were averaged across recording sites. Shading represents SEM across recording sites.

Examining lucky trials at sites with increasing and decreasing responses to impulsive failures revealed distinctive responses. At the failure-decreasing sites, dopamine initially decreased after the go signal and subsequently increased (Figure 4B, blue trace). By contrast, the failure-increasing sites exhibited a predominantly positive dopamine response (Figure 4C, red trace). To determine which component of the dopamine response was specific to the lucky saccades, for each lucky trial we matched normal trials (≥100ms) from the same reward condition with a similar cue-to-go interval. Matching the reward condition controlled for reward-dependent modulation. Matching the cue-to-go interval controlled for the longer cue-to-go intervals in lucky trials (1091 vs. 993 ms). Modulations were enhanced in lucky relative to matched normal trials (Figure 4B and 4C; p = 0.0004 for failure-decreasing sites and p = 0.0039 for failure-increasing sites, Cluster-based permutation test).

Variability in saccade latency may dilute a saccade-specific response when traces are aligned to the go signal^28^. Therefore, to further control for response to saccade, we repeated the analysis after aligning the responses to saccade onset (Figure S6A and S6B). In normal trials, the response was even smaller when aligned to saccade onset than to the go signal, indicating that normal saccades evoked little dopamine activity and that the response was primarily sensory rather than motor (Figure S6A and S6B). As expected, aligning lucky trials to saccade onset rather than to the go signal had little effect because their saccade timing variability was small relative to the dynamics of the dopamine response. Thus, the responses in lucky trials could not be explained by responses to the saccade itself.

We also examined whether lucky responses were modulated by reward and found that failure-decreasing, but not increasing, sites were modulated by reward (Figure S6C and S6D). However, because lucky trials were rare and failure-increasing sites only comprised a small fraction of the sites, the negative result for failure-increasing sites should be interpreted cautiously. Finally, given that the very small dopamine response during normal saccades was better aligned to the go signal than to saccade onset (Figure S6), we further examined the relationship between cue-evoked dopamine activity and sensory-motor parameters. We found that dopamine responses to the cue were similar for short- and long-latency saccades (Figure S7C and S7D), but that cue responses were modestly modulated by cue location, with a small contralateral preference (Figure S7E and S7F).

The responses to fortuitous successes indicated that coding of self-generated errors extended to trials with positive outcomes. The lucky and normal saccades were followed by identical overt sensory events but evoked different dopamine responses, indicating that error coding could not be explained solely by sensory feedback. Finally, dopamine responses preceded reward delivery, indicating that error coding emerged before the external reward feedback.

### Dopamine responses in choice task reflect behavioral preferences and choice errors

Next, we examined dopamine signals during a choice task in which monkeys had to choose one of two targets. This paradigm allowed us to: (1) characterize dopamine activity during decision formation, (2) test whether dopamine would be recruited when the wrong target was selected, and (3) infer the subjective value monkeys assigned to competing options.

In the choice task, the monkeys had to choose between two simultaneously presented targets defined by the same reward-probability and reward-magnitude cues as used in the single-target task (Figure 5A). The temporal structure and fixation requirements were the same as in the single-target task, except that two targets appeared during the cue epoch, and the monkeys were free to select either target after the go signal. Selecting one target caused the unselected target to disappear. The monkeys then had to continue fixating on the selected target until the associated reward was delivered or omitted. To reduce the number of experimental conditions, we mostly focused on choice offers with close or equal EVs, where choices revealed how the monkeys traded off reward probability against magnitude. Nevertheless, we confirmed that the monkeys’ behavior followed the expected pattern when EVs differed substantially.

**Figure 5.**
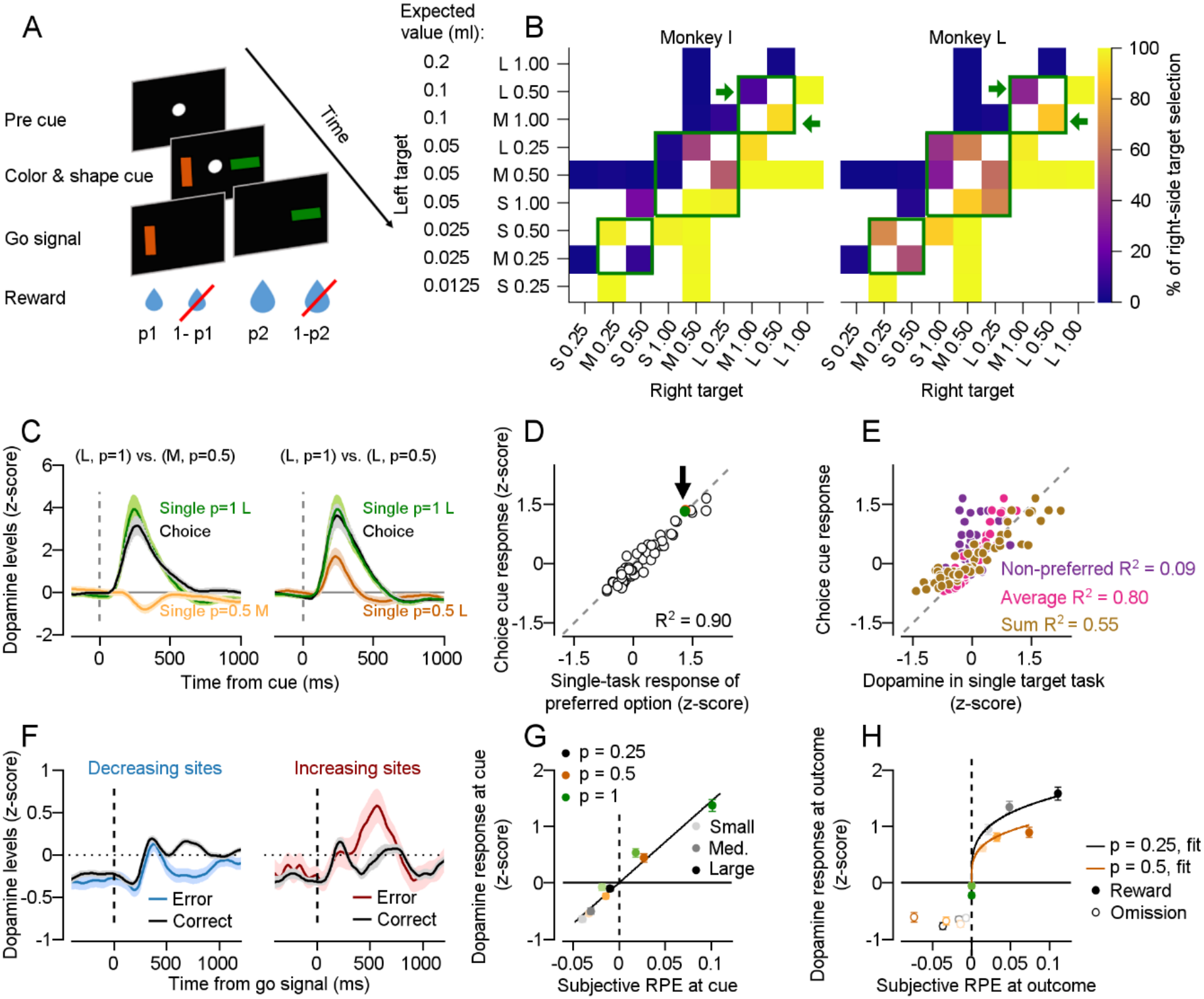
Caudate dopamine signals during value-based choice. **A.** Schematic of the choice task. Two targets indicated reward probability and magnitude using the same cues as in the single target task. After the fixation target disappears, the monkey saccades to a target and receives its associated reward or omission. **B.** Choice behavior for each monkey. Color indicates the fraction of trials in which the monkey selected the right-side target. Targets are ordered by expected value (shown in the left column). Green squares mark equal-EV choice offers. Labels on the axis denote the reward magnitude (L, M and S for large, medium and small) and the reward probability (0.25, 0.5, 1). **C**. Averages across recording sites of cue aligned dopamine signals for two example choice offers from monkey I (N = 21): p = 1 large vs. p = 0.5 medium (left) and p = 1 large vs. p = 0.5 large (right). Black traces show the choice cue responses, and colored traces show the corresponding single target task conditions (green, p = 1 large; light orange, p = 0.5 medium; orange, p = 0.5 large). **D**. Comparison of the average across recording sites of the choice cue responses with direction-matched single target responses to the behaviorally preferred option. Each circle represents one choice offer, direction, and monkey. The arrow points to the two example choice offers shown in **C**. R^2^ shows the coefficient of determination. Responses were averaged 100–750 ms after cue onset. **E.** Same as **D**, using the single target response to the non-preferred option (purple), the mean response to both options (magenta), and their summed responses (brown). **F.** Average across trials of the dopamine signals in choice error and matched-correct trials, shown separately for recording sites with decreasing (N = 265 trials, left) and increasing (N = 70 trials, right) failure responses. Choice-error trials are shown in blue for failure-decreasing sites and red for failure-increasing sites; matched-correct trials are shown in black. Choice errors were defined as trials in which the monkey selected the lower EV option and were matched with trials of the offer condition in which the monkey selected the larger EV. **G, H.** The dopamine response as a function of subjective RPE in the cue **(G**) and at the outcome (**H**); each circle represents one reward condition. Colors indicate reward probability and the light-to-dark gradient indicates reward magnitude. Responses were averaged from 100–750 ms after cue or outcome onset. In **H**, filled and open circles indicate reward delivery and omission. In **F**, shading represents SEM across trials; elsewhere, shading or error bars represent SEM across recording sites.

Choice behavior revealed consistent preferences between monkeys (Figure 5B, Pearson’s *r* = 0.943, p = 6.19 × 10^−1^^5^). For choice offers with different EVs, the monkeys preferred the higher-EV target (probability of 0.98 and 0.97 for monkeys L and I). For equal EV choice offers, highlighted by the green squares in Figure 5B, the monkeys preferentially selected the target offering the larger but less probable reward (probability of 0.65 and 0.86 for monkeys L and I, examples marked by green arrows in Figure 5B), indicating risk-seeking behavior.

We next examined which of the two options was represented by the cue-evoked dopamine response. Example responses suggested that choice cue responses followed the behaviorally preferred target (Figure 5C). To test this across all choice offers, we compared each choice cue response to the single target response of the preferred option matched to direction. The two responses closely followed the identity line (*R*^2^_identity_ = 0.90; Figure 5D). Alternative representations based on the nonpreferred option, the mean of the two options, or their sum showed substantially poorer correspondence with the choice cue response (Figure 5E). Thus, the choice cue responses were well explained by the single-target response to the behaviorally preferred option.

The strong preference for the higher-EV target allowed us to define choice errors as completed trials in which the monkeys selected the lower-EV option. If error mechanisms were engaged after the choice, we would expect dopamine to code this error. Alternatively, choice might not engage error; for example, because it reflects a strategy such as exploration. In that case, we would not expect to observe dopamine modulation. We grouped sites by the single target impulsive failure response polarity (Figure 3) and then compared their responses on choice errors vs. the corresponding correct trials. This allowed us to link dopamine responses across impulsive failures and choice errors while avoiding biases that might arise from selection based on polarity in choice responses.

The dopamine signals diverged after the go signal (Figure 5F). Choice errors evoked decreases in sites with failure-decrease responses and increases in sites with failure-increase responses. Quantification of the post go signal responses showed significant modulation in both monkeys for the decreasing group (Monkey I: *p_cluster_* = 0.0016; Monkey L: *p_cluster_* = 0.0002; cluster-based permutation tests). The increasing group only reached significance in Monkey I (*p_cluster_* = 0.0086) but contained very few trials in Monkey L (N=57 and N=13 for Monkeys I and L). This divergence persisted after further matching to the cue-to-go interval and to the saccade latency. The same divergence between correct and error was evident when aligned to saccade onset (Figure S8B) and in each monkey individually (Figure S8C and S8D) but did not appear during the cue in either the failure-increasing or decreasing groups (Figure S8A).

This similarity in coding polarity between choice errors and impulsive failures suggests a common code for different types of self-generated error. The timing of this coding, which preceded reward outcome, strengthens the conclusion that self-generated error coding did not require external reward feedback. Finally, the emergence of the response solely after the cue epoch suggests that these errors were not caused by misevaluation at cue presentation. Together with the responses to impulsive failures and lucky trials (Figures 3 and 4), these results indicate that dopamine signals self-generated errors.

Based on choice behavior, we estimated the subjective value associated with each target. We used a utility maximization model (see Methods), which reliably captured monkey preferences, had few parameters, and shared the same structure as the model fitted to the dopamine responses (Figure 1H), thus enhancing the interpretability of the results. The risk-seeking behavior resulted in supra-linear scaling (*α_behavior_* = 1.19) of reward magnitude relative to probability. This pattern was the opposite of the one observed in the dopamine responses at reward delivery (Figure 1H), where reward magnitude scaled sublinearly (*α_DA_* = 0.32). Thus, the pattern of RPE coding at reward delivery could not be explained by the monkeys’ subjective valuation^20^. To test this directly, we recalculated RPEs at the cue and reward delivery using subjective values instead of objective values and compared them to the dopamine response. Because the supra-linearity was modest, the resulting RPE estimates were highly similar to the objective RPEs used in the single-target analysis (Figure 1F and 1H), and the conclusions remained unchanged. Specifically, the cue-evoked dopamine responses strongly correlated with the subjective-value-based RPEs (Figure 5G), as they did with EV-based RPEs, and the nonlinear relationship between RPE and dopamine at reward delivery was preserved (Figure 5H).

## Discussion

We measured dopamine release across the primate caudate while two monkeys performed tasks in which errors arose either from the stochastic structure of the task or from the monkeys’ own behavior. Three main findings emerged. First, dopamine coded RPEs about external events. Cue responses followed a canonical RPE based on expected value, and during choice they followed the value of the option the monkey preferred (Figures 1 and 5). Responses at reward delivery were canonical in sign but compressed with respect to reward magnitude (Figure 1). Second, the responses to reward omission were organized along the anterior-posterior axis: most sites exhibited the canonical decrease, whereas a subset of posterior sites showed increases (Figure 2). Third, self-generated errors evoked dopamine responses that generally followed the polarity of omission responses at each site (Figures 3–5), with larger than expected amplitudes from RPE coding at sites showing dopamine increases (Figure 3).

At the cue, dopamine integrated reward magnitude and probability as the expected value, and changed sign at the mean expected value, as predicted by canonical RPE models (Figure 1F). At reward delivery, the responses retained the canonical RPE structure: they were absent for certain rewards and larger for less probable ones, but scaled sublinearly with reward magnitude (Figure 1H). This concave scaling of dopamine responses with magnitude has been reported in mice^6^. Our results show how concave scaling integrates with probability and that it is not inherited from the animal’s valuation. Behaviorally, the monkeys were risk-seeking (Figure 5B), which in utility theory corresponds to supralinear weighting of magnitude^29,30^. Recomputing the RPEs from behaviorally derived subjective values left the compression intact (Figure 5H). This differs from reports that dopamine responses follow the animal’s utility function^21^. Under temporal-difference (TD) learning, outcome responses propagate back to predictive cues^31^, so a compressed outcome signal should eventually yield similarly compressed cue responses and risk-averse choices, yet we observed neither. Thus, the cue and outcome responses were unlikely to reflect a single value function learned by TD, and the valuation guiding choice was not simply inherited from the dopamine outcome signal.

At most sites, failures evoked dopamine decreases that were indistinguishable from responses to reward omission (Figure 3E), suggesting that the dopamine system treated failures as prediction errors. This is not a priori necessary. Impulsive fixation breaks can reflect deliberate disengagement^32,33^, and lower-value choices could reflect exploration^34,35^; in either case the outcome would be anticipated and should evoke little RPE. More fundamentally, an agent with full knowledge of its own upcoming actions would predict the consequences of its failures, leaving nothing to signal. The decreases therefore imply that the predictions entering the RPE computation reflected the intended value, rather than the actions the animal was about to take. This is supported by the choice task, in which the cue responses reflected the value of the preferred option (Figure 5D) and did not differ between trials that ended in correct and erroneous choices (Figure S8A). This points to a distinction across the processes that assign value, those that select actions^36^, and those that generate impulsive actions. The dopaminergic system was, in effect, ‘surprised’ by the animal’s own behavior.

Not all sites, however, treated failures and omissions alike: at the omission-increasing sites, failures evoked much larger responses than omissions (Figure 3). At these sites, the failure responses departed from RPE predictions in both sign and magnitude. In typical RPE accounts, a failure, like an omission, signals a worse-than-expected outcome and should decrease dopamine, yet these sites responded to both with increases. The increases were not an inverted RPE, since the same sites coded cue value with the canonical sign (Figure S3B). Nor were they an unsigned RPE, which predicts smaller failure than omission responses, since reward expectation before the go signal is discounted by later failures and delay, yet failure responses were larger in every condition (Figure 3F). Moreover, increases also followed lucky saccades, which ended in success (Figure 4C). Thus, these sites responded with increases to outcomes of either valence, and were the most strongly driven by outcomes of the animal’s own actions.

Departures from canonical RPE coding have been described before^24,37–39^, but differ from what we observed. Some dopamine neurons are excited by aversive events but not by the omission of either reward or aversive stimuli^8,40,41^. The posterior location of the sites departing from RPE coding parallels the rodent striatum, where RPE coding dominates anterior and medial regions, and action- and salience-related signals emerge posteriorly^42–44^. These increases are consistent with increases to non-rewarding and even negative events, but do not account for the combined coding of cues and movements that we observed. Movement-related dopamine in the same region encodes value-free action prediction errors, which were the largest for unexpected actions^45^. This account fits our observations. Self-generated errors are rare actions that might deviate from the predicted action, and they evoked dopamine increases (Figures 3–5). By contrast, normal saccades, which were likely fully predicted, evoked little or no response (Figure 4 and Figure S7). Our results thus point to a multiplexed signal that combines canonical value coding at cues and rewards, with increases after omissions and, even more strongly, after unexpected actions of the animal itself.

The dopamine gradient from anterior to posterior in the primate caudate follows connectivity and provides a feedback mechanism for controlling unexpected actions. The caudate head mainly receives prefrontal input, whereas the body receives input from the frontal eye field and parietal cortex^46–48^ and contains many neurons that are modulated by eye movements^49,50^. The body is causally linked to eye movements^51,52^ and has access to eye movement circuitry through the nigro-collicular pathway^53^. Posterior sites are thus positioned to use dopamine feedback generated by unexpected actions to modulate the oculomotor circuits that produced them, providing a mechanism for action-related errors that could influence future movements. Direct evidence that the dopamine gradient aligns with the oculomotor territory of the caudate remains to be explored in future work.

In summary, we found that the caudate dopamine monitors both external events and the outcomes of the animal’s own actions. At most sites, failures evoked canonical decreases that were indistinguishable from responses to reward omission. This indicates that the predictions underlying dopamine signals reflected intended rather than actual behavior. By contrast, at a subset of posterior sites, dopamine increased after outcomes of either valence, and most strongly after self-generated ones. These two components were organized along the caudate’s anterior-posterior axis, in line with its contribution to eye movements. Thus, different striatal regions receive different dopamine signals after errors, depending on whether the error originated in the world or in the animal’s own behavior.

## Methods

### Animals and ethics

Neural and behavioral data were collected from two female Macaca fascicularis monkeys (monkeys L and I; 4–4.5 kg). All procedures were approved in advance by the Institutional Animal Care and Use Committee of the Hebrew University of Jerusalem.

### Surgical procedures and viral injections

We implanted head holders and, in a second surgery, a round recording chamber (19-mm inner diameter). The chamber was positioned over the frontal eye field (approximately AC +2 mm anterior–posterior and 15 mm lateral in atlas coordinates) and tilted 25° from the medial plane to access the caudate. Caudate stereotaxic localization was verified by post-implant MRI, and electrophysiological mapping. Identification was based on the electrode depth relative to MRI and atlas anatomy and on characteristic electrophysiological features, including the low firing rate and extracellular waveform of medium spiny neurons, the presence of tonically active neurons with broad extracellular spikes, and the transition in neural activity encountered between the cortex, white matter and striatum.

The GRAB-DA2m plasmid (pAAV-hSyn-GRAB_DA2m; Addgene #140553) was packaged in AAV9 under the human synapsin promoter by the ELSC Viral Core (titers: 1.9 × 10^13^ vg/ml in monkey L; 2.14 × 10^13^ vg/ml in monkey I). Before monkey injections, expression was confirmed histologically after injection into mouse striatum. For viral injections, low-viscosity silicone fluid (polydimethylsiloxane, viscosity 1 cSt at 25 °C; Merck) was loaded into a 1-ml syringe and thick-walled tubing (0.25-mm inner diameter, 50–80 cm long; Thomas Recordings). The silicone fluid provided a visible boundary with the viral solution that allowed the injected volume to be monitored. Before each viral injection penetration, a single recording electrode was lowered to map the caudate and identify its upper and lower boundaries based on extracellular activity. The electrode was then removed, and a 35-gauge injection micropipette (Thomas Recordings) was lowered along the same trajectory. Injection depths were adjusted according to local caudate thickness.

At each injection site, 1.5 μl was delivered at 15 nl/s. In Monkey L, we injected the caudate along 9 tracks, with 3–6 injection depths per track separated by 2 mm. In Monkey I, we injected the caudate along 16 tracks, with 5–12 injection depths per track separated by 1 mm. The denser injection in Monkey I may have contributed to the stronger and more consistent signal observed in this monkey. Overall, injections were performed on 8 and 11 days in Monkeys L and I, with 1–2 injection tracks performed per day. The monkeys were awake during the injections. We did not observe any behavioral side effects following viral injection. Recordings began approximately four weeks after the final injections, and clear signals were still observed even one year after injection.

As a dopamine-independent fluorescence control, in monkey L we injected AAV9-hSyn-eGFP (1 × 10^13^ vg/ml) at two locations more than 4 mm from the GRAB-DA2m injection sites, after completion of the caudate recordings. Approximately 2 μl was delivered at multiple depths using the same procedure we used for GRAB-DA injection.

### Fiber photometry recordings

Dopamine-dependent fluorescence was measured using a fiber-photometry system (Doric Lenses). On each recording day, an optical fiber was lowered acutely through the recording chamber to a selected location within the caudate and was removed at the end of the recording. Recordings were obtained using custom 200/220-μm optical fibers with a 45° conical tip (NA 0.37; Doric Lenses) and iiFMC4 fluorescence minicubes (Doric Lenses). Fluorescence signals were sampled at 1 kHz. Dopamine-sensitive GRAB-DA2m fluorescence was excited at 460–490 nm, and fluorescence emission was collected at 500–550 nm in monkey I and 500–540 nm in monkey L.

We performed several controls to verify that the recorded signals were dopamine-dependent. First, in Monkey I, we used 433–439 nm isosbestic excitation (N = 7 sessions, including the current and other behavioral tasks). Second, to further confirm dependence on GRAB-DA activation and to control for potential residual signals in the isosbestic channel due to imperfect sensor characterization or optical limitations, we performed control recordings using 400–410 nm excitation in both monkeys (Monkey L: N = 3 and Monkey I: N = 2 sessions). The 400–410 nm excitation band lies below the GRAB-DA2m isosbestic point and produces dopamine-dependent fluorescence changes in the opposite direction, whereas movement or hemodynamic artifacts are expected to affect both wavelengths similarly. For the excitation controls, we used both alternating and non-alternating recordings to confirm that alternation itself did not introduce artifacts.

Third, we performed control recordings from GFP-expressing sites in Monkey L (N = 8). Fiber photometry recordings from these sites showed increases in fluorescence but lacked the temporal modulations and task-related responses observed at GRAB-DA injection sites. Fourth, in control sessions (N = 4), we recorded from locations along the fiber tracks where no virus was injected. These recordings did not evidence the temporal modulations and task-related responses observed at GRAB-DA injection sites. This absence of signals was also observed along the track before reaching GRAB-DA-expressing regions. Finally, our recordings were performed in the striatum, a region with dense dopaminergic innervation, where GRAB-DA has been shown to exhibit negligible cross-reactivity with other catecholamines, thus minimizing the possibility that the observed signals arose from non-dopaminergic sources^18,54^.

### Experimental behavioral setup and task design

After recovery from head holder surgery, the monkeys were trained to sit in a primate chair (Crist Instruments), consume liquid food rewards (baby food mixed with water and infant formula), fixate, and make eye movements to visual targets. Visual stimuli were displayed on a CRT monitor with a refresh rate of 85 Hz, positioned 64 cm from the monkeys’ eyes. Stimuli were presented on a dark background in a dimly lit room. A computer running behavior control software (Maestro) controlled stimulus presentation, trial timing and reward delivery. Eye position was measured at 1 kHz using an EyeLink 1000 Plus infrared eye-tracking system (SR Research) and stored for offline analysis.

### Single-target task

The monkeys performed a visually guided saccade task with manipulations of reward probability and magnitude. Each trial began with the presentation of a central fixation target, which the monkey was required to fixate for 1000 ms. A peripheral bar then appeared 5° to the left or right. Its color and orientation jointly indicated one of three reward probabilities (0.25, 0.5, 1) and magnitudes (0.05, 0.1, 0.2 ml), yielding nine conditions. In monkey L, color indicated probability and orientation indicated magnitude; this mapping was reversed in monkey I. This reversal controlled for effects related to a particular visual feature rather than reward value. The order of trials within each block was randomized while ensuring balanced sampling of all conditions.

The monkeys maintained central fixation for 800–1200 ms until the disappearance of the fixation target, which served as the go signal. The monkeys then had 600 ms to acquire the peripheral target. After target acquisition, fixation was maintained for an additional 650–850 ms, after which the indicated reward was delivered or omitted according to the probability associated with the cue. Fixation was required within a rectangular window that was typically 3 × 4 degrees, with minor adjustments across task epochs and monkeys. During the saccade epoch, the vertical tolerance was often widened, particularly for monkey I, because pupil size changes could produce artifactual vertical eye-position shifts due to crosstalk in the eye-tracking software. Because the required movements were horizontal, this adjustment reduced false movement violations without altering the task-relevant saccade requirement.

Trials were separated by a fixed 1.5 s intertrial interval. Trials violating the behavioral requirements at any stage of the trial were terminated and classified as failed trials. Following a failed trial, the same reward condition was presented again on the next trial.

### Choice task

In separate blocks, the monkeys performed a choice version of the task. The temporal structure and fixation requirements were the same as in the single-target task, but two peripheral targets were presented simultaneously during the cue epoch, one on each side of fixation. Each target signaled its reward probability and magnitude using the same visual mappings as in the single-target task. Following the go signal, the monkeys were free to select either target by making a saccade to it. Once a target was selected, the unselected target disappeared, and the monkey was required to maintain fixation on the selected target until its associated reward was delivered or omitted. Choice trials were organized into two blocks with different sets of offer pairs. In one block, the 0.5–M condition served as a common reference offer and was paired with condition with larger or smaller EV: 0.25–S, 0.25–M, 0.5–S, 0.5–L, 1–M, or 1–L. A second block contained the following selected pairings: 0.25–S vs. 0.25–M, 0.25–M vs. 0.5–S, 0.25–L vs. 0.5–M, 1–S vs. 0.25–L, 1–S vs. 0.5–S, 1–S vs. 0.5–M, 1–M vs. 0.25–L, 1–M vs. 0.5–L, and 1–L vs. 0.5–L. This design restricted the number of possible combinations while sampling both clearly separated and closely matched expected values.

### Behavioral analysis

Eye position and trial events were analyzed offline. Saccade onset was defined as the first post-go sample at which the eye position deviated by ≥3° from central fixation; latency was measured from go. Unless otherwise stated, analyses only included successful trials without fluorescence artifacts.

Failure analyses were restricted to first-attempt failures during the cue epoch. Failure probability was the fraction of trials ending in failure for each reward condition. Failure hazard was estimated with the Nelson–Aalen estimator, treating cue-period failures as events and successful trials as right-censored at go, in 25-ms bins. Successful trials with saccade latencies <100 ms were classified as lucky trials. Choice identity was determined online after the go signal as the target closer to the eye after the first saccade (defined online as eye velocity > 80°/s) and cross-checked offline based on eye-position traces; selection of the lower-value option was classified as a choice error.

### Fiber photometry preprocessing

The continuous fluorescence signal was high-pass filtered at 0.05 Hz to remove slow drifts and then smoothed with a Gaussian kernel (σ = 32 ms). For each recording session and task, the baseline mean and SD were calculated from the last 500-ms pre-cue period pooled across all trials and used to convert fluorescence traces to z-scores.

Z-scoring was used to reduce between-recording variability. We verified that the main results were preserved when the fluorescence signal was expressed as ΔF/F instead. Trials containing large fluorescence transients, defined as any sample with an absolute z-score ≥15, were classified as artifacts and excluded from the analysis.

### Dopamine response analysis

Unless otherwise stated, the dopamine responses were quantified hierarchically so that recording sites, rather than individual trials, constituted the independent observations. Trials were first averaged within each reward condition and movement direction at each recording site. Population averages and SEM were subsequently calculated across recording sites. For the cue-response analyses, trials immediately following a failed trial were excluded because the same reward condition was repeated after a failure, making the upcoming cue predictable.

Cue responses and the initial outcome analyses pooled across sites were quantified as mean z-scored fluorescence 100–750 ms after event onset. The 750-ms endpoint for cue responses was chosen to precede the earliest possible go signal, which occurred 800 ms after cue onset, leaving a margin to account for the smoothing window. In analyses of spatial organization, omission responses were quantified over 100–500 ms to capture the early response; failure responses used the same window.

Because choice errors were rare, often many choice conditions did not have an error at a given site. Therefore, error and matched-correct responses were pooled across trials within each response-polarity group, and as a result, the mean and SEM in these analyses were calculated across trials rather than sites.

Recording sites were classified using two different polarity definitions, corresponding to externally generated and self-generated outcomes. For analyses of probabilistic reward omission, sites were classified as omission-increasing or omission-decreasing according to the sign of their mean response 100–500 ms after the expected reward time averaged across the six conditions in which omissions could occur. For analyses of self-generated errors including impulsive failures, choice errors, and lucky trials, responses were quantified as the difference between error and matched correct trials 100–500 ms after time of error onset. For analyses directly comparing failure and omission responses, omission polarity was determined independently using a split-half procedure to avoid biases arising from using the same omission trials for both classification and comparison. Within each recording site and reward condition, eligible omission trials were ordered chronologically and assigned alternately to two halves. Even-ranked trials were used to classify sites as omission-increasing or omission-decreasing, whereas odd-ranked trials were held out and used to estimate omission responses independently.

### Trial matching

Each failed trial was matched to correct trials from the same recording site, reward condition, and cue location. Correct traces were sampled at the same time relative to cue onset as the failure and averaged, controlling for residual cue-evoked activity.

Each lucky trial was matched with normal-latency trials from the same recording site and reward condition. To control for timing of the go signal, the analysis was performed only using normal trials with cue-to-go intervals within ±10 ms of the lucky trial.

Each choice-error trial was matched to correct trials from the same recording with the identical choice offer and spatial cue arrangement, in which the higher-value option was selected. As a timing control, the analysis was repeated using the closest matched-correct trial within ±20 ms of either the cue-to-go interval or saccade latency of the error trial.

### Choice-task dopamine analysis

For each monkey and choice offer, the preferred option was defined as the one selected more often. Choice-task cue responses were compared to single-target responses from the corresponding behavioral session and recording location. For each offer, the single-target response to each option was taken from the same cue location in which it appeared in the choice task. Four candidate representations were evaluated: the preferred option, the non-preferred option, the mean of the two options, and their sum. Correspondence between choice responses and single-target predictions was quantified using an identity-based coefficient of determination, with the prediction fixed to *y* = *x*.

### RPE and utility models

Objective reward prediction errors were calculated from the experimentally defined reward probabilities and magnitudes. At cue onset, RPE was defined as the expected value of the presented condition minus the mean expected value across the nine equally probable conditions. At reward delivery, RPE was *m*(1 − *p*), and at reward omission it was −*pm*, where *p* is reward probability and *m* is reward magnitude.

To test the nonlinear scaling of reward magnitude in dopamine responses, we used the same RPE structure while replacing reward magnitude by a power-transformed magnitude, 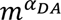. For reward delivery, the model was 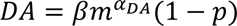. For cue responses, 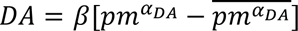, where the mean was calculated across the nine task conditions. The linear model corresponded to 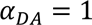.

Subjective values were estimated from choice behavior using a power-utility model, 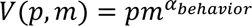. Choice probabilities were modeled using a logistic choice rule based on the difference in subjective value between the two offered options:

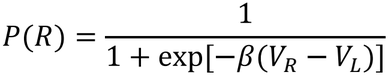

where *V_R_*and *V_L_* are the subjective values of the two options and *β* determines the choice sensitivity. The model was fitted by maximum likelihood to pooled choice behavior from both monkeys. To prevent unequal numbers of repetitions from biasing the fit, trials were weighted so that each offer pair contributed equally within each behavioral recording.

The resulting behavioral *α_be_*_ℎ*avior*_ was then used to calculate subjective RPEs without refitting it to the dopamine data: 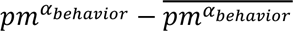 at the cue, 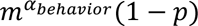 at reward delivery, and − 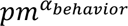 at reward omission. Dopamine responses were compared to these subjective RPEs to test whether the nonlinear reward-magnitude dependence of dopamine could be explained by the monkeys’ behavioral valuation.

### Anatomical localization

Recording sites were reconstructed from chamber coordinates, recording depth, and post-implant MRI. Anterior–posterior position was defined relative to the anterior-posterior commissure (AC–PC) axis and analyzed separately in each monkey. For categorical analyses, sites were classified as posterior to AC or at/anterior to AC. An interactive visualization of the recording sites and their dopamine responses is available at: https://elsc.huji.ac.il/wp-content/plugins/elsc-joshua-dopamine-viewer/viewer/index.html.

### Statistical analysis

Statistical analyses were performed using two-sided tests with a significance threshold of *p* < 0.05. Pearson correlations were used to test linear associations; Spearman correlations were used for reward-to-cue ratios because a single influential outlier was identified by a MAD-based modified z-score and confirmed by leave-one-out Pearson analysis. Paired comparisons and tests of within-site differences against zero used Wilcoxon signed-rank tests, whereas comparisons between independent groups used Mann–Whitney U tests. Fisher’s exact test was used for categorical comparisons of omission-response polarity across anatomical regions.

To identify periods in which the dopamine responses differed between paired trial types, we used two-sided cluster-based permutation tests^55^. For choice errors, the statistical unit was the matched error trial, and error-minus-matched-correct traces were tested from 0–1000 ms after the go signal. For lucky trials, lucky-minus-matched-normal traces were first averaged within each recording site from −400–1000 ms after the go signal, and recording sites were used as the statistical units in the go-aligned cluster test. Adjacent time points passing a pointwise threshold of *P* < 0.05 were grouped into clusters. Cluster significance was assessed by comparing the observed clusters to a null distribution generated by randomly reversing the sign of each paired difference trace (5,000 permutations or exact permutation testing when feasible). For the analysis of reward value modulation on lucky trials, response windows were defined using the crossings of the mean go-aligned lucky and matched-normal traces within each failure-response group.

### AI-assisted code development

ChatGPT (OpenAI) was used to assist in the development, refinement, and debugging of custom data analysis and visualization code. OpenAI Codex was used to assist in developing the interactive three-dimensional visualization of the anatomical distribution of recording sites. The authors reviewed the code and verified its outputs.

## Acknowledgments

We thank Maya Sherman of the ELSC Viral Core for preparing the viral vector and Tirza Kreisel for her assistance in confirming GRAB-DA2m expression in the mouse striatum. We thank Noga Larry for her valuable comments on the manuscript. This research was supported by the Israel Science Foundation (grant no. 1033/25). Y.H. was supported by a fellowship from the Azrieli Israel Center for Addiction and Mental Health (ICAMH).

## Declaration of generative AI and AI-assisted technologies in the manuscript preparation process

During the preparation of this work, the authors used ChatGPT (OpenAI) to improve the language, clarity, and organization of the manuscript. The authors reviewed and edited the content and take full responsibility for the published article.

---

**Figure S1.**
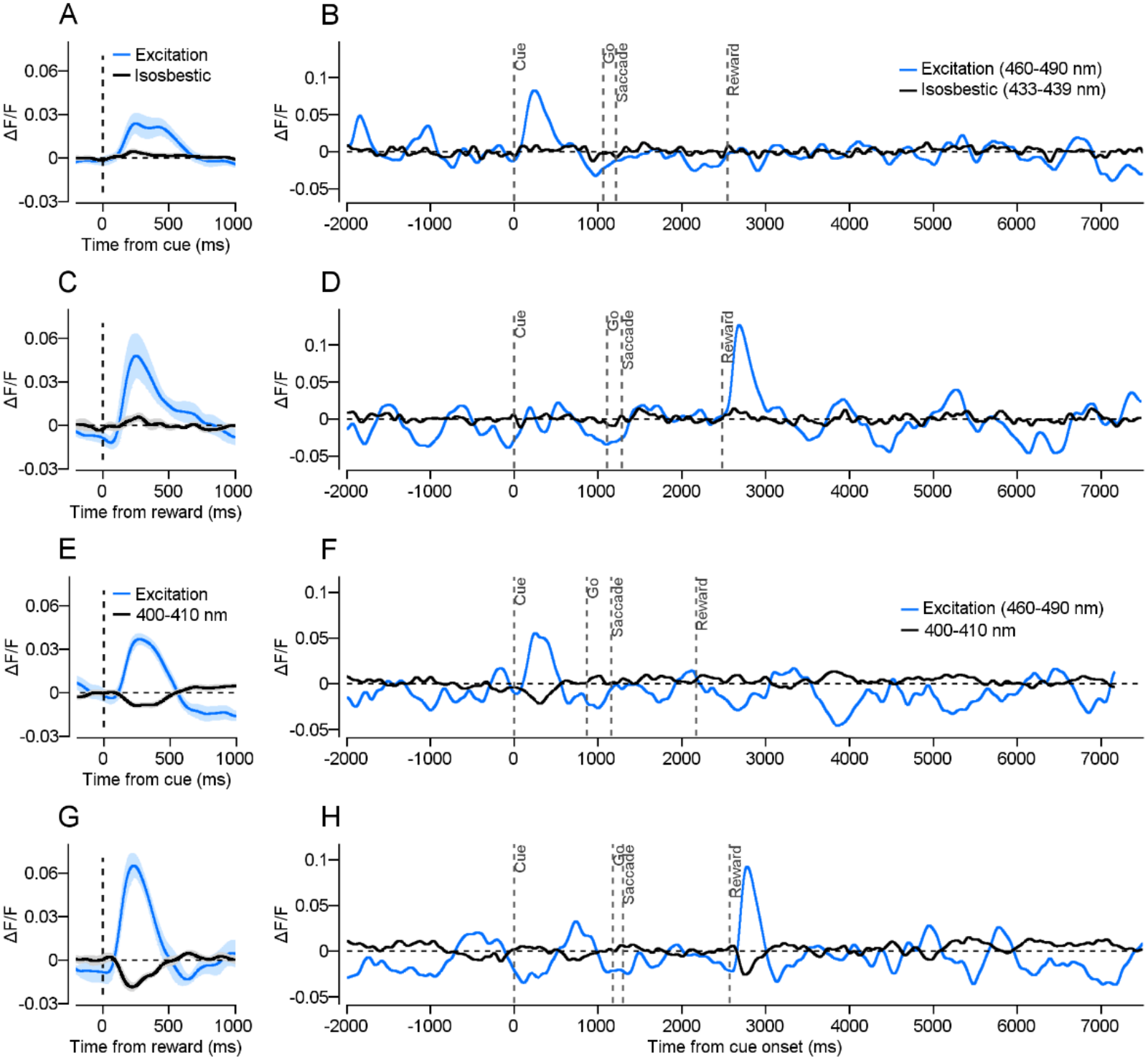
Control excitation wavelengths during dopamine responses. **A, C.** Average ΔF/F signals aligned to cue onset (**A**) and reward delivery (**C**), comparing GRAB-DA excitation (460– 490 nm) with the isosbestic control (433–439 nm). **B, D.** Example trial traces corresponding to **A** and **C**, showing a certain (p=1) large-reward trial (**B**) and an uncertain (p=0.25) large-reward trial (**D**). **E–H.** Same as **A–D**, using 400–410 nm excitation instead of the isosbestic control. For GRAB-DA2m, excitation below the isosbestic point in this range is expected to produce a dopamine-dependent signal with opposite polarity to excitation at 460–490 nm, while leaving non-dopaminergic signals, such as movement artifacts and hemodynamic responses, unchanged. This polarity inversion is demonstrated in the averaged responses (**E, G**) and representative traces (**F, H**). All example trial traces (**B, D, F, H**) are from the same recording site. Fluorescence emission was collected at 500–550 nm for all excitation wavelengths. Shading represents SEM across trials.

**Figure S2.**
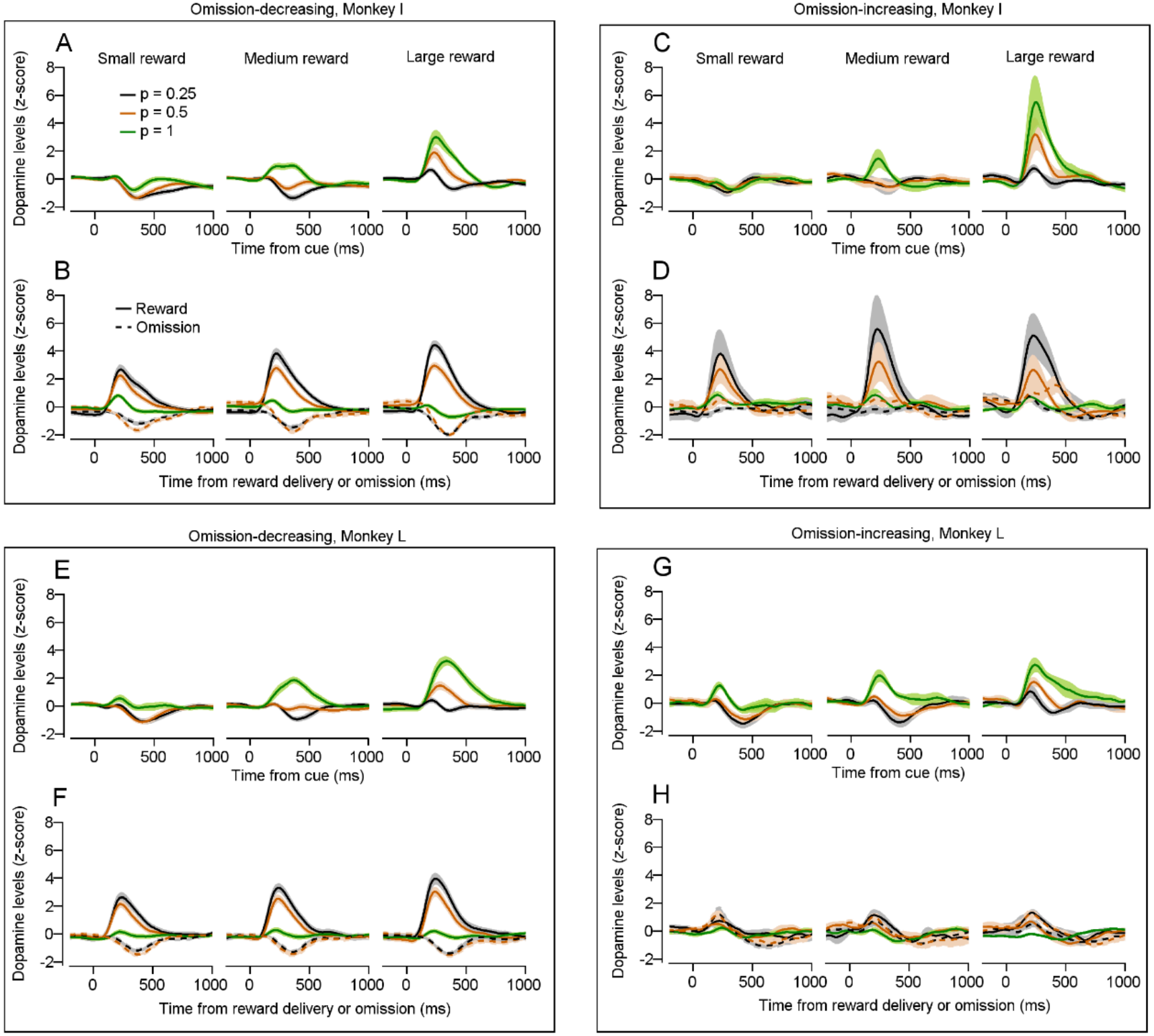
Cue responses are preserved in omission-increasing sites. Each box shows the average responses to the cue (top) and outcome (bottom). Boxes represent different groups of recording sites, separated by monkey (Monkey I: top row; Monkey L: bottom row) and by the sign of the omission response (decreasing: left column; increasing: right column). **A, B** show responses from omission-decreasing sites in Monkey I (N = 21 sites), **C, D** show responses from omission-increasing sites in Monkey I (N = 4), **E, F** show responses from omission-decreasing sites in Monkey L (N = 18), and **G, H** show responses from omission-increasing sites in Monkey L (N = 4). Colors indicate reward probability and panels indicate reward magnitude. Dashed lines correspond to omission events, and solid lines correspond to cue or reward delivery. Shading represents SEM across recording sites.

**Figure S3.**
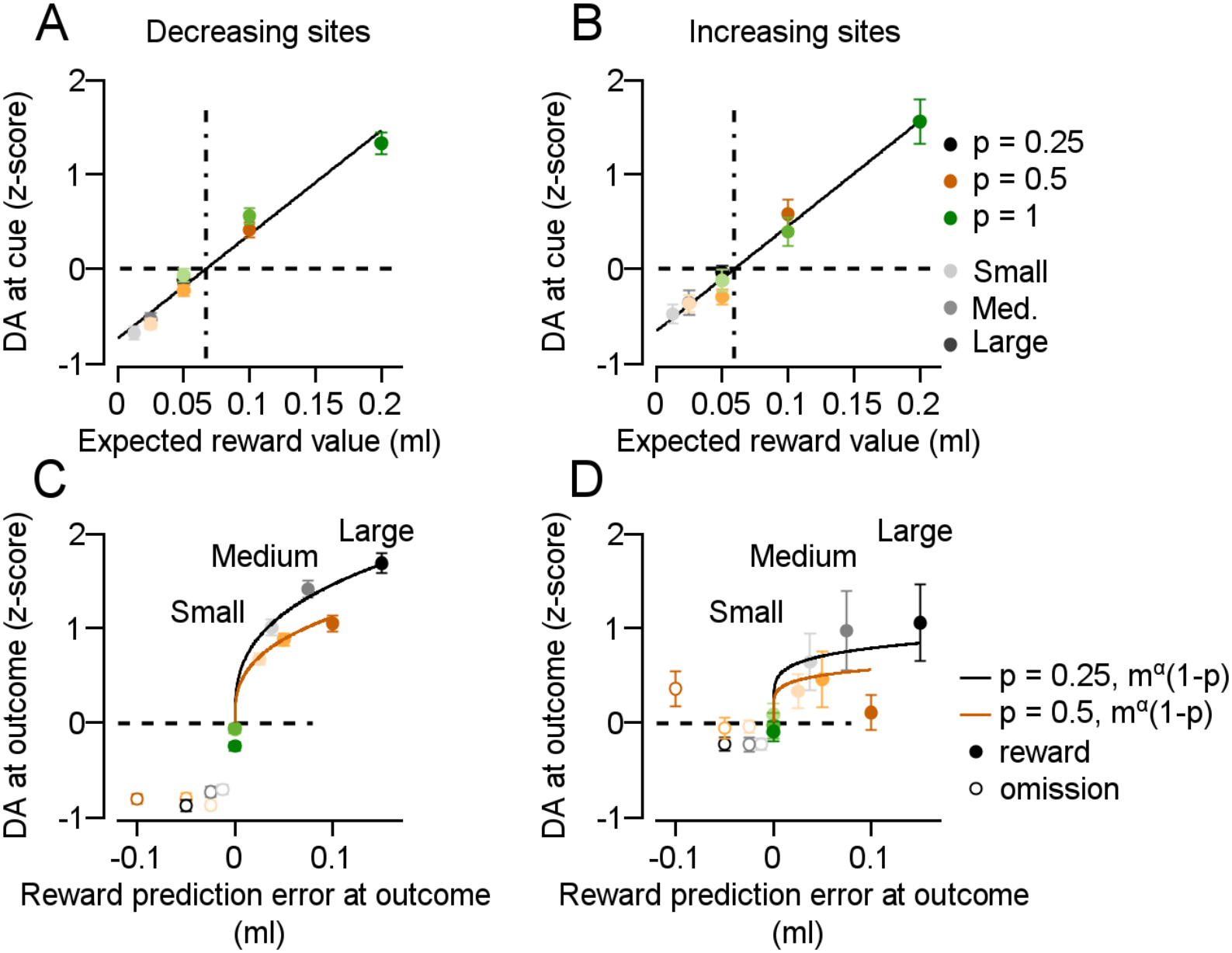
Reward-value coding in omission-decreasing and omission-increasing sites. **A, B.** Mean cue response as a function of expected reward value in omission-decreasing **(A**) and omission-increasing (**B**) sites. Each circle represents one reward condition; colors indicate reward probability and light-to-dark shading indicates reward magnitude. The vertical dashed line marks the mean expected value across the nine task conditions, and solid lines show linear fits. **C, D.** Mean outcome response as a function of objective reward prediction error in omission-decreasing (**C**) and omission-increasing (**D**) sites. Filled and open circles indicate reward delivery and omission. Solid curves indicate the sublinear reward-magnitude models. Error bars represent SEM across recording sites.

**Figure S4.**
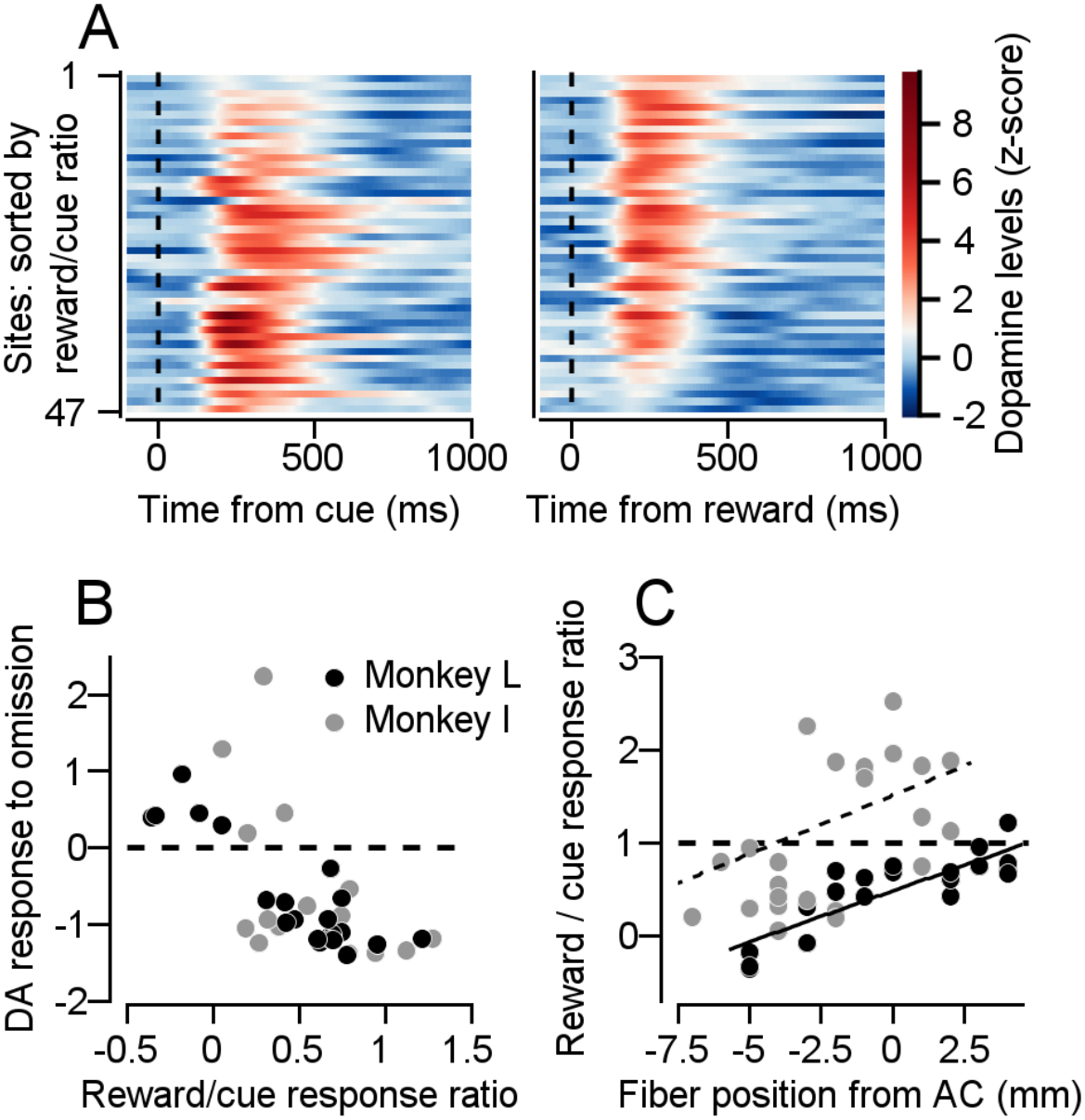
Anatomical organization of dopamine responses along the caudate. **A.** Dopamine signals aligned to cue onset in the P = 1, large condition (left) and reward delivery in the P = 0.5, large condition (right). Each row represents one recording site, which are ordered by their reward-to-cue response ratio. **B.** Relationship between the reward-to-cue response ratio and omission response across recording sites. Each circle represents one recording site, and colors indicate monkeys. The reward-to-cue ratio was calculated from the p=0.5 large-reward response and p=1 large-reward cue response, both averaged from 100–750 ms after event onset; omission responses were averaged from 100–500 ms after omission in the p=0.5 large-reward condition. **C.** Relationship between the reward-to-cue response ratio and recording position along the caudate anterior–posterior axis, defined by the anterior commissure–posterior commissure (AC–PC) axis. Responses were averaged over 100–750 ms following cue onset and reward delivery. Each circle represents one recording site. Colors indicate monkeys, lines show linear fits, solid for Monkey L and dashed for Monkey I. In B and C, one outlier (reward-to-cue response ratio = 4.88, omission response = −0.64 z-score, anterior–posterior position = −4 mm relative to AC) was omitted from the plots for visualization purposes only but was retained in all statistical analyses (see Methods).

**Figure S5.**
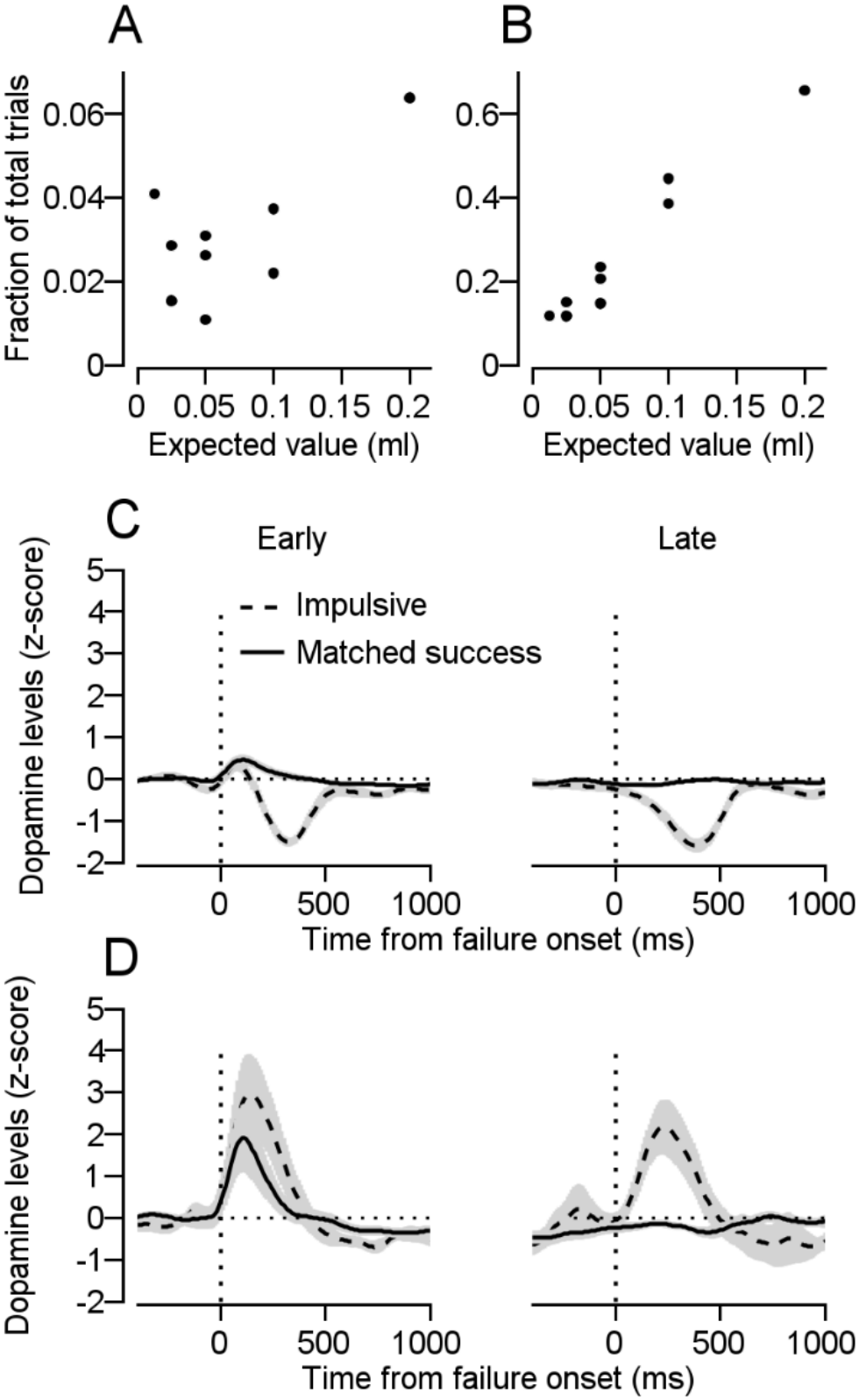
Dopamine responses to early and late impulsive failures. **A, B.** Fraction of trials failed at the cue epoch as a function of expected value in monkey I (**A,** Pearson’s r = 0.672, p = 0.0475) and monkey L (**B,** Pearson’s r = 0.977, p = 5.84 × 10^−6^). Each circle represents one reward condition. **C, D.** Dopamine signals aligned to failure onset for early (0–400 ms after cue onset, left) and late (800–1200 ms, right) impulsive failures (dashed) and matched correct trials (solid), shown separately for failure-decreasing (**C**) and failure-increasing (**D**) recording sites. N = 34 failure-decreasing sites for both early and late failures; N = 11 and 9 failure-increasing sites for early and late failures. Shading represents SEM across recording sites.

**Figure S6.**
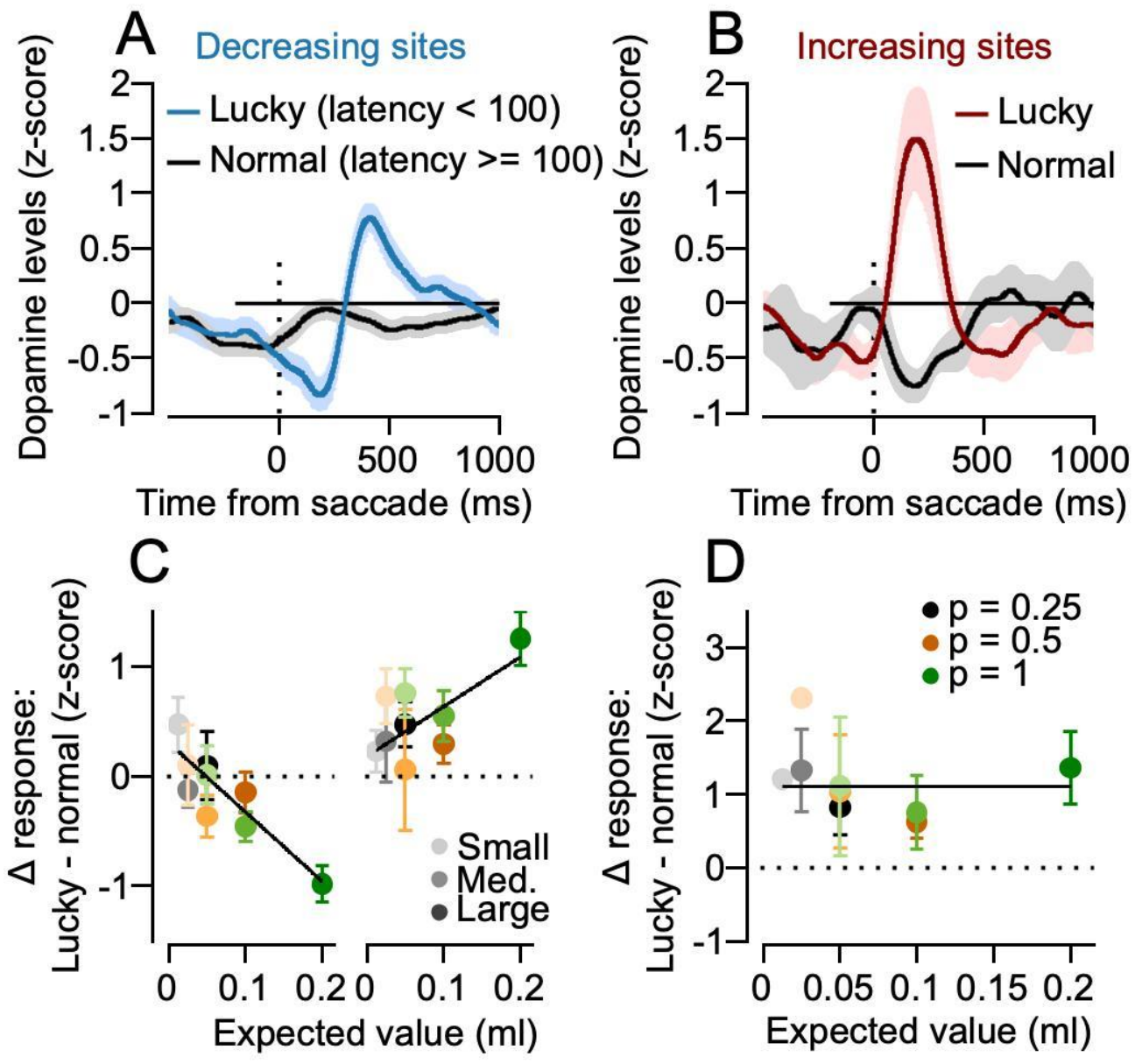
Dopamine responses to fortuitous successes. **A, B.** Saccade aligned dopamine signals during lucky trials and normal latency trials matched for reward condition and cue-to-go interval, shown separately for failure-decreasing (**A**, N = 36) and failure-increasing (**B**, N = 9) recording sites. Lucky trials are shown in blue (A) and red (B); normal-latency trials are shown in black. **C.** Relationship between the lucky minus normal dopamine response and expected value in failure-decreasing sites. Responses were quantified in two go-aligned time windows defined by the crossing of the mean lucky and normal traces: an early period from go onset to the upward crossing (0–364 ms, Pearson’s r = −0.449, p = 7.01 × 10⁻⁷) and a late period from the crossing to 700 ms after go (365–700 ms, r = 0.292, p = 0.0018). **D.** Same as **C**, for failure-increasing sites. Quantified during the positive response period bounded by the upward and downward crossings of the mean traces (94–532 ms, Pearson’s *r* ≈ 0, *p* = 0.9999). Pearson correlations were calculated across recording site × reward condition observations, whereas plotted points represent condition means across recording sites. Colors indicate reward probability and a light-to-dark gradient indicates reward magnitude. Shading and error bars represent SEM across recording sites.

**Figure S7.**
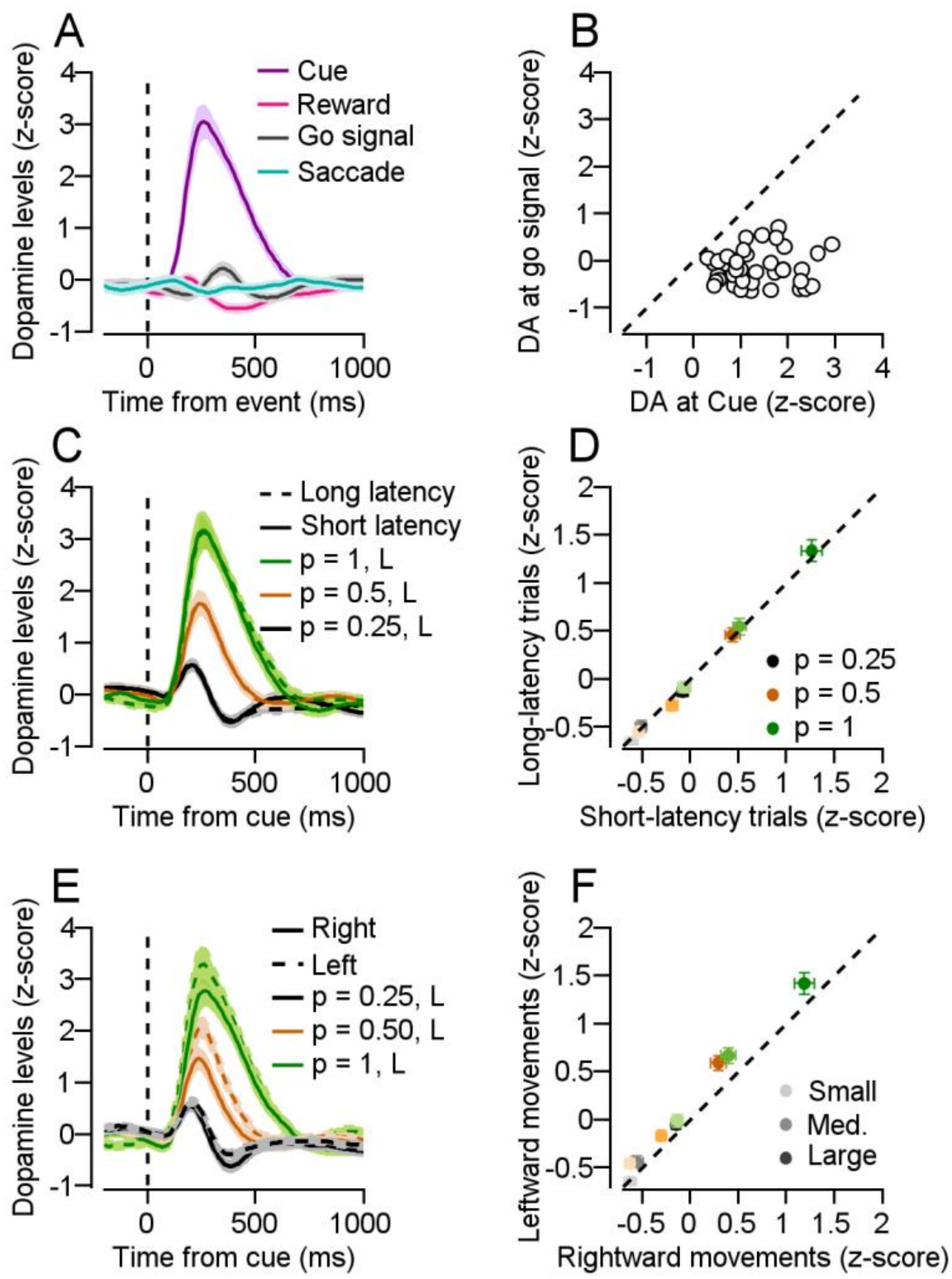
Weak modulation of caudate dopamine by sensorimotor features. **A**. Dopamine signals aligned to cue onset, reward delivery, go signal, and saccade onset for the P = 1, large reward condition. **B**. Comparison of cue and go signal responses across recording sites. Each circle represents one recording site. Horizontal and vertical axes show the mean cue and go signal responses. **C**. Cue-aligned dopamine signals for short and long latency trials in three large reward conditions. Trials were divided by a within-site, direction- and condition- specific median split. Solid and dashed lines indicate short and long latency trials. Colors indicate reward probability. **D**. Comparison of cue responses on short and long latency trials across all nine reward conditions. Each circle represents one reward condition. Horizontal and vertical axes show the mean responses on short and long latency trials. Colors indicate reward probability and a light-to-dark gradient indicates reward magnitude. **E**. Same as **C**, comparing rightward and leftward trials. Solid and dashed lines indicate rightward and leftward trials. **F**. Same as **D**, comparing mean cue responses on rightward and leftward trials across all nine reward conditions. Shading and error bars represent SEM across recording sites.

**Figure S8.**
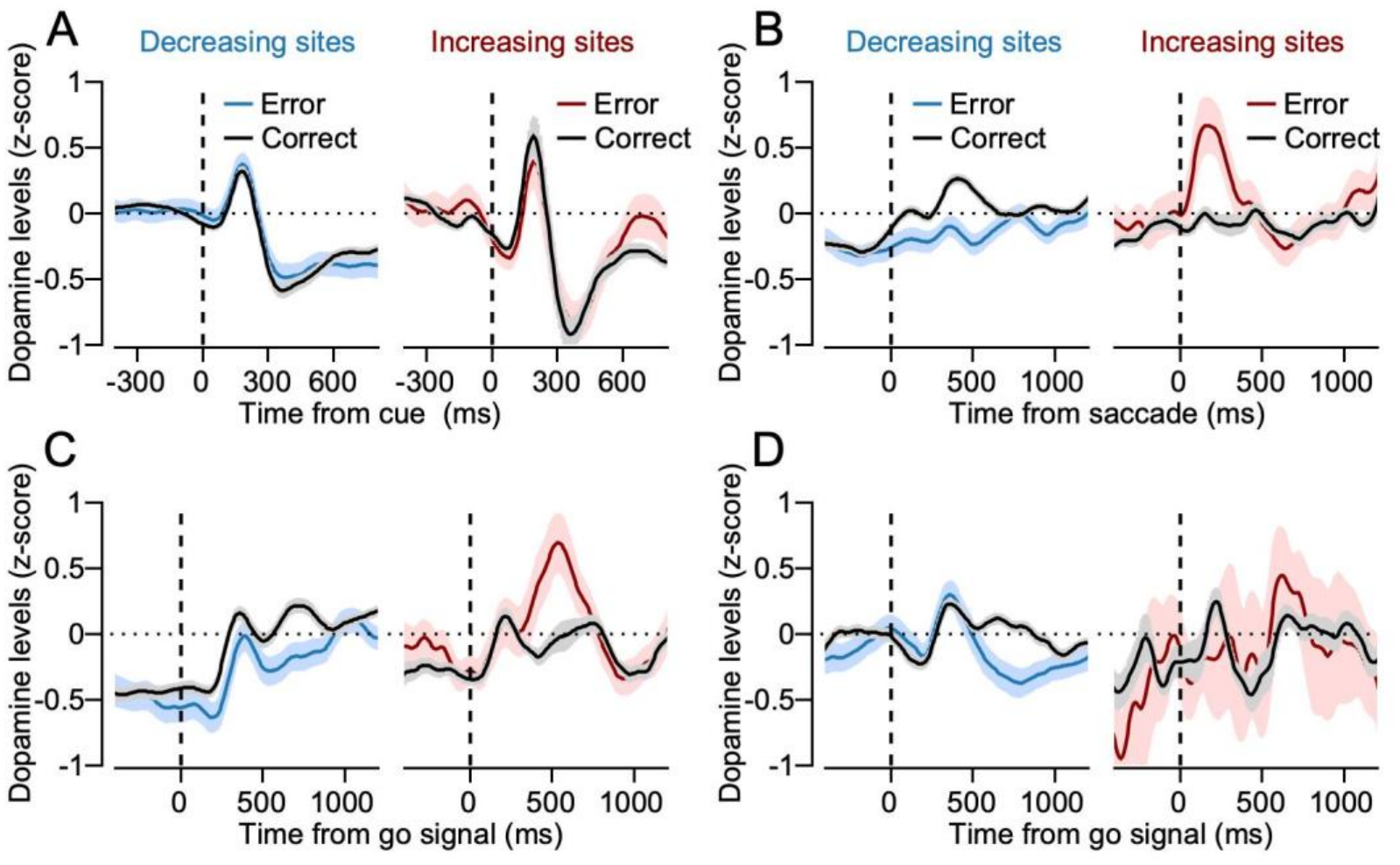
Dopamine responses to choice errors emerge after the choice. **A, B.** Dopamine signals in choice-error and matched-correct trials aligned to cue onset (**A**) and saccade onset (**B**), shown separately for recording sites with decreasing and increasing failure responses (**A:** N = 188 and 59 trials; **B:** N = 265 and 70 trials). **C, D.** Go-signal-aligned responses shown separately for monkey I (**C**) and monkey L (**D**). N = 139/57 for monkey I and N = 126/13 for monkey L, failure-decreasing/increasing trials. Choice-error trials are shown in blue (failure-decreasing sites) and red (failure-increasing sites); matched-correct trials are shown in black. Shading represents SEM across trials.

